# A 5′-end licensing axis enables transcription elongation and splicing across long first introns

**DOI:** 10.64898/2026.12.22.773227

**Authors:** Hao Yun, Suying Wang, Kang Wang, Lin Xu, Yanan Chang, Haichao Zhou, Peixuan Jia, Xiujuan Qu, Hong Cheng

## Abstract

Metazoan genes frequently harbor long first introns, which expand regulatory potential but pose intrinsic barriers to transcription elongation and splicing. How these barriers are overcome remains unclear. Here, we identify a 5′-end licensing axis comprising the cap-binding complex (CBC), ZC3H18, and U1 snRNP (U1) that resolves these challenges. CBC recruits its metazoan-specific partner ZC3H18 to the first exon of nascent transcripts, where ZC3H18 promotes U1 engagement at the first 5′ splice site (5′ss). Using degron systems, we show that ZC3H18-mediated early U1 recruitment licenses productive elongation, particularly in genes with exceptionally long first introns and weak 5′ss, whereas splicing defects are preferentially associated with first introns displaying less extreme features. Together, our findings establish first 5′ss recognition as a checkpoint for productive transcription and reveal how coupling this checkpoint to the 5′ cap mitigates the inherent constraints imposed by long first introns in metazoan genes.

## Main

Long first introns are a hallmark of metazoan genes, often spanning tens of kilobases and in some cases exceeding 100 kb.^1–3^ These expansive genomic regions serve as critical regulatory landscapes, enriched with diverse cis-regulatory elements such as CpG islands,^4^ chromatin signatures,^5,6^ and sequence motifs for transcription.^7,8^ At the same time, their exceptional length and distinctive nucleotide composition impose substantial challenges to processive RNA polymerase II (RNAPII) elongation and efficient co-transcriptional pre-mRNA splicing.^9–14^

Compared with exons, introns are generally enriched in AT content,^15,16^ which intrinsically impedes transcription elongation by RNAPII. High AT content weakens RNA-DNA hybrids formed between the nascent transcript and the DNA template, thereby reducing elongation complex stability.^10,17^ In addition, AT-rich sequences are less likely to form stable RNA secondary structures for preventing RNAPII backtracking.^9,10^ Moreover, intronic AT-rich regions frequently harbor sequences resembling polyadenylation signal (PAS), with a consensus of A[A/U]UAAA, which can be recognized by the cleavage and polyadenylation (CPA) machinery, leading to premature transcription termination.^11,12^ To mitigate these risks, cells employ safeguarding mechanisms, among which U1 small nuclear ribonucleoprotein (U1 snRNP; hereafter U1) plays a central role.^18–23^ By base-pairing with canonical and cryptic 5′ splice sites (5′ss), U1 prevents premature transcription termination through both splicing-dependent and splicing-independent mechanisms.^18–29^ In the latter context, U1 binding suppresses recognition of intronic PAS and also directly facilitates RNAPII progression through long genes.^18,19,23–29^

The splicing of long first introns presents an additional layer of complexity in metazoans. While short introns are typically defined and spliced via an intron-centric mechanism, long introns often rely on exon definition.^13,30^ In this mode, spliceosome assembly initiates across an exon, requiring coordinated recognition of an upstream 3′ss and a downstream 5′ss.^13,30^ This presents a fundamental problem for long first introns: they lack an upstream 3′ss, rendering the standard exon-definition model inadequate for recognizing the first 5′ss. How the cell licenses both transcription and accurate splicing of these exceptionally long first introns remains an open question.

A potential clue might lie at the very 5′ end of the nascent transcript. Shortly after transcription initiation, RNAPII pauses to allow addition of the 5′ cap,^31,32^ which is bound by the nuclear cap-binding complex (CBC), composed of CBP80, CBP20, and the associated factor ARS2.^33–36^ However, while CBC has been implicated in transcription initiation and pause-release,^37–40^ its functions in transcription elongation remain largely unexplored. Early in vitro studies in metazoans and later work in plants linked CBC to splicing of cap-proximal introns.^41–43^ However, whether CBC globally regulates splicing of first introns in metazoans and how this is achieved mechanistically have remained unclear. CBC acts as a central hub at the 5′ end, recruiting distinct effectors that direct nascent RNAs toward different fates.^44–46^ One such effector is ZC3H18, which is well-known for linking CBC to the NEXT-exosome pathway for the co-transcriptional degradation of pervasive and antisense transcripts (also known as PROMPTs).^47–49^

Here, we unexpectedly identify ZC3H18, together with CBC and U1, as a 5′-end licensing axis that alleviates the transcriptional and splicing constraints associated with long first introns. ZC3H18, as a metazoan-specific CBC partner, is broadly loaded onto the first exon of nascent transcripts, where it facilitates U1 engagement at suboptimal first 5′ss. Through this mechanism, the CBC–ZC3H18–U1 axis promotes productive RNAPII elongation across long first introns and facilitates their efficient splicing.

### Acute degradation of CBP80 results in progressive loss of TT-seq signals across first introns

To study the direct and global role of CBC in transcription regulation of metazoan genes, we knocked in a Flag tag together with FKBP12 to *CBP80* through CRISPR/Cas9-mediated gene editing (Fig. 1a). In this cell line, CBP80 protein level was reduced to 12% of the level in untreated cells at 2 h after the addition of dTAG-13 (Fig. 1b). To evaluate transcriptional consequences of CBP80 loss, we performed transient transcript sequencing (TT-seq) at 0 h and 12 h after CBP80 depletion, with two biological replicates (Extended Data Fig. 1a,b). Consistent with previous reports implicating CBC in transcription initiation and pause-release,^37–40^ global TT-seq signals across the full length of expressed genes were reduced upon CBP80 depletion (Fig. 1c and Extended Data Fig. 1c). Notably, this reduction was more apparent when comparing signals near the transcription termination site (TES) to those at the transcription start site (TSS) (Fig. 1c and Extended Data Fig. 1c), suggesting global transcription elongation defects.

**Fig. 1:**
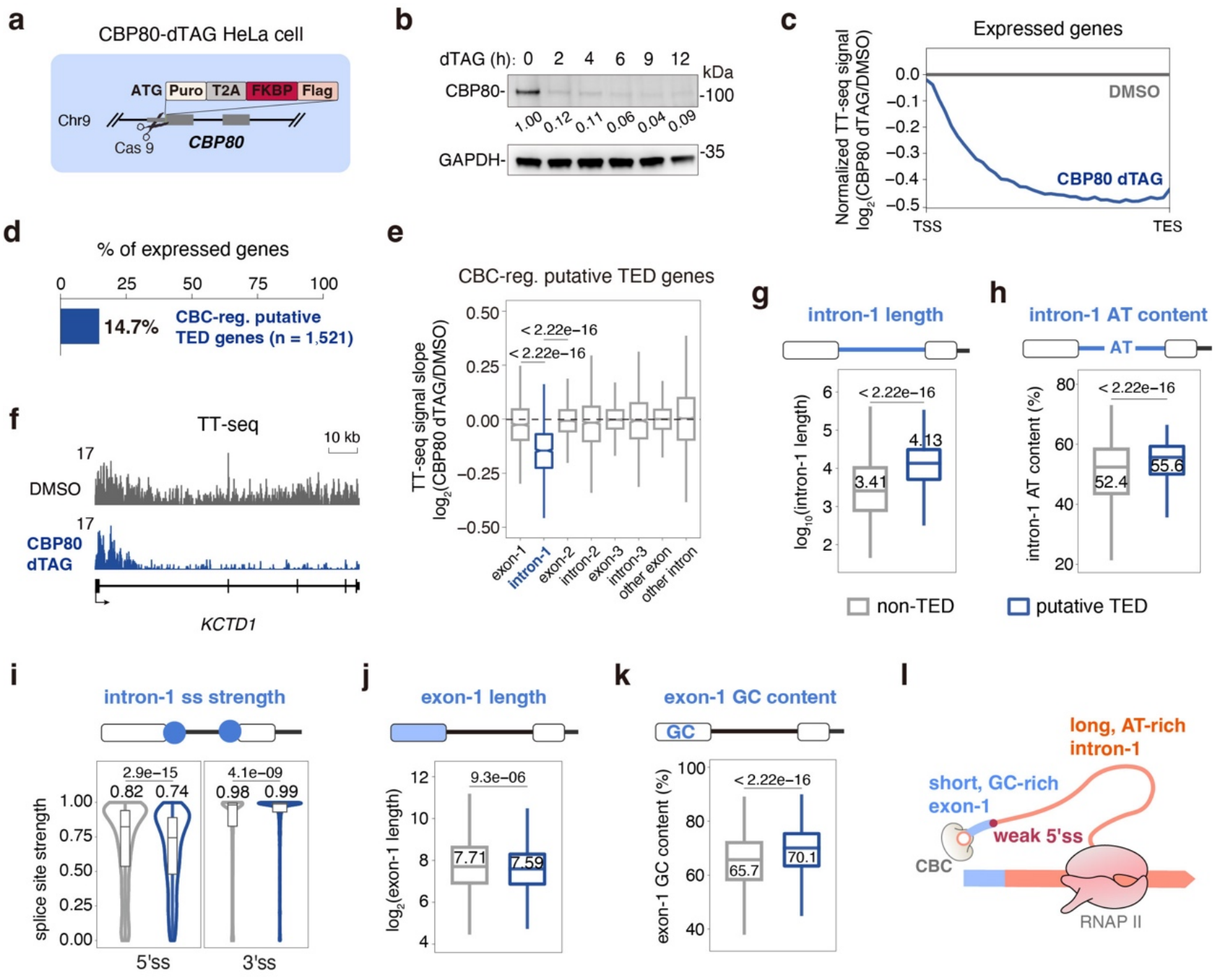
CBP80 degradation causes a progressive reduction in TT-seq signal across long first introns. **a**, Strategy for generating the CBP80-dTAG cell line using CRISPR-Cas9-mediated genome editing. **b**, Western blotting showing CBP80 protein levels in CBP80-dTAG cells treated with dTAG-13 for the indicated times. Quantified CBP80 signals were normalized to GAPDH and are shown relative to the 0-h time point below each lane. A representative blot is shown; n = 3 independent biological replicates. **c**, Metagene profile showing DMSO-normalized changes in TT-seq signal across all expressed genes (n = 10,380, FPKM ≥ 1; two biological replicates), from the TSS to the TES, after 12 h of CBP80 degradation. **d**, Bar plot showing the percentage of putative TED genes (dTAG/DMSO TCS < 0.7, *P* < 0.05 by empirical Bayes moderated t-test, n = 1,521) among all expressed genes following CBP80 degradation. **e**, Boxplot showing the slopes of TT-seq signal changes across the indicated regions of putative TED genes following CBP80 degradation. Statistical significance between adjacent regions was assessed using a two-tailed Wilcoxon rank-sum test: exon-1–intron-1, *P* < 2.22e-16; intron-1–exon-2, *P* < 2.22e-16; exon-2–intron-2, *P* = 0.0036; intron-2–exon-3, *P* = 1.2e-06; exon-3–intron-3, *P* = 0.17; intron-3–other exons, *P* = 0.021; other exons– other introns, *P* = 0.17. **f**, TT-seq signal at the *KCTD1* locus in CBP80-dTAG cells treated with DMSO or dTAG-13 for 12 h. **g**–**k**, Boxplots and a violin plot comparing the intron-1 length (g), intron-1 AT content (h), intron-1 5′ss and 3′ss strength (i), exon-1 length (j), and exon-1 GC content (k) between TED genes (n = 1,521) and non-TED genes (dTAG/DMSO TCS ≥ 1, n = 3,177). Two-tailed Wilcoxon rank-sum test for g–k. **l**, Schematic diagram depicting that CBC likely facilitates the transcription elongation in genes characterized by a short, GC-rich first exon and a long, AT-rich first intron with a weak 5′ss.

To quantify possible elongation changes at the gene level, we calculated a transcription completion score (TCS) for each gene, defined as the ratio of TT-seq signal within the terminal 15% region of gene body to that within the initial 15% region. Using this metric, we identified a total of 1,521 genes (14.7% of expressed genes) that exhibited a marked reduction in TCS (dTAG/DMSO < 0.7, *P* < 0.05) upon CBP80 degradation; these genes were classified as putative transcription elongation defective (TED) genes (Fig. 1d and Extended Data Fig. 1d).

To determine where elongation defects originated primarily, we compared TT-seq signal slopes across various genic regions. For each region, the TT-seq signal was divided into 50 equal bins, and the slope was calculated by linear regression of CBP80-loss-induced changes in TT-seq signal density against bin position.

Intriguingly, this analysis demonstrated that the steepest decline occurred within the first intron (Fig. 1e). Representative tracks of individual genes, such as *KCTD1*, showed that this signal attenuation originated within the first intron (Fig. 1f). These data indicate that CBC preferentially facilitates efficient RNAPII elongation across the first intron. In support of this notion, 79.8% (n = 1,213) of putative TED genes displayed a pronounced reduction in TT-seq signal toward the 3′ region of the first intron relative to its 5′ region (Extended Data Fig. 1e).

First-intron elongation defects could potentially arise from premature transcription termination driven by intronic polyadenylation (IPA).^26,50,51^ To examine this possibility, we performed QuantSeq to map polyadenylated 3′ ends following CBP80 depletion.^52^ QuantSeq revealed increased first-intron IPA in 22.5% of putative TED genes, compared with only 1.8% of non-TED genes (Extended Data Fig. 1f–1h). Thus, despite its enrichment among TED genes, increased IPA cannot account for the majority of first-intron elongation defects caused by CBP80 depletion. Together, these findings indicate that CBC primarily promotes efficient RNAPII elongation across the first intron.

### Gene features associated with sensitivity to CBP80 depletion

To identify gene features associated with sensitivity to CBP80 depletion, we examined how changes in TCS relate to gene architecture and sequence composition, focusing on the first exon and first intron. Genome-wide correlation analyses showed that the reduction in TCS correlated positively with first-intron length, first-intron AT content, and first-exon GC content (Extended Data Fig. 2a–2c), but negatively with first-exon length and first 5′ splice-site (5′ss) strength (Extended Data Fig. 2d,e). No consistent relationship was observed between first-intron 3′ss strength and TCS changes (Extended Data Fig. 2f).

**Fig. 2:**
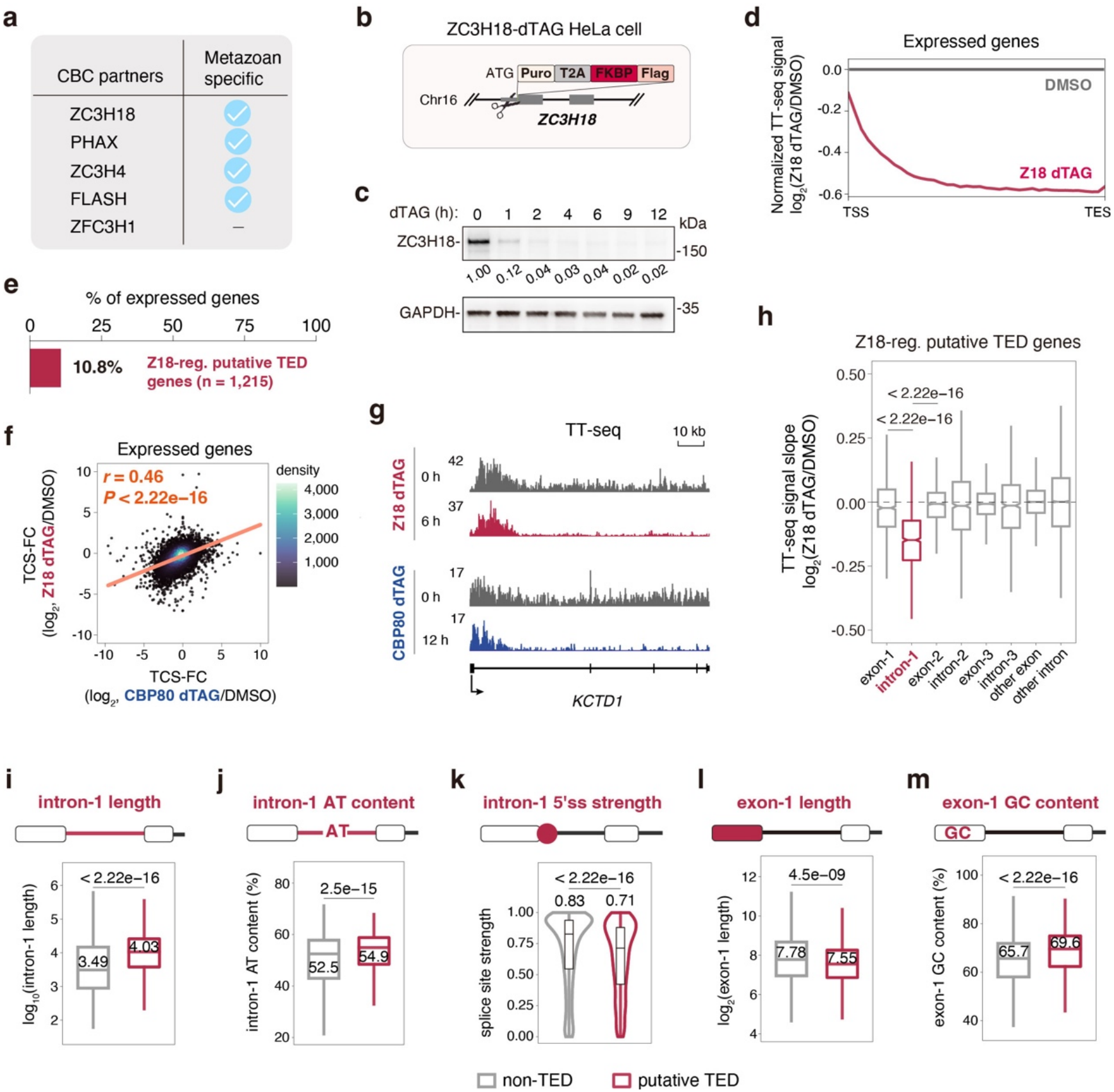
ZC3H18 co-regulates a substantial population of genes with CBP80. **a**, Schematic of CBC effectors, with metazoan-specific effectors indicated by blue ticks. **b**, Strategy for generating the ZC3H18-dTAG cell line using CRISPR-Cas9-mediated genome editing. **c**, Western blotting showing ZC3H18 protein levels in ZC3H18-dTAG cells treated with dTAG-13 for the indicated times. Quantified ZC3H18 signals were normalized to GAPDH and are shown relative to the 0-h time point below each lane. A representative blot is shown; n = 3 independent biological replicates. **d**, Metagene profiles showing DMSO-normalized changes in TT-seq signal across all expressed genes (n = 11,237, FPKM ≥ 1; two biological replicates), from the TSS to the TES, after 6 h of ZC3H18 degradation. **e**, Bar plot showing the percentage of putative TED genes (dTAG/DMSO TCS < 0.7, *P* < 0.05 by empirical Bayes moderated t-test, n = 1,215) among all expressed genes following ZC3H18 degradation. **f**, Correlation of TCS changes in ZC3H18- versus CBP80-depleted cells across all expressed genes (n = 10,235). Spearman correlation coefficient and *P* value are indicated. Orange line, linear regression fit. **g**, TT-seq signals at the *KCTD1* locus in CBP80-dTAG and ZC3H18-dTAG cells treated with DMSO or dTAG-13 for 12 h and 6 h, respectively. **h**, Boxplots showing the slopes of TT-seq signal changes across the indicated regions of putative TED genes following ZC3H18 degradation. Statistical significance between adjacent regions (two-tailed Wilcoxon rank-sum test): exon-1–intron-1, *P* < 2.22e-16; intron-1–exon-2, *P* < 2.22e-16; exon-2–intron-2, *P* = 0.62; intron-2–exon-3, *P* = 0.22; exon-3–intron-3, *P* = 0.11; intron-3–other exons, *P* = 8.7e-06; other exons–other introns, *P* = 0.93. **i**–**m**, Boxplots and a violin plot comparing the intron-1 length (i), intron-1 AT content (j), intron-1 5′ss strength (k), exon-1 length (l), exon-1 GC content (m) between putative TED genes (n = 1,215) and non-TED genes (dTAG/DMSO TCS ≥ 1, n = 3,542). Two-tailed Wilcoxon rank-sum test for i–m.

Consistent with these genome-wide trends, CBP80-regulated putative TED genes contained, on average, longer first introns with moderately higher AT content than non-TED genes (Fig. 1g,h). Their first 5′ss were significantly weaker (Fig. 1i). TED genes also tended to have shorter and more GC-rich first exons (Fig. 1j,k). We note that the distribution of all these features apparently overlapped between TED and non-TED genes, suggesting that no single feature is sufficient to distinguish CBP80-sensitive genes. Together, these analyses identify a combination of architectural and sequence features associated with CBP80-sensitive genes.

Further analysis revealed an interdependence between first-intron length and 5′ss strength. When genes were stratified by first-intron length, first introns larger than 10 kb generally harbor significantly stronger 5′ss than shorter ones (Extended Data Fig. 2g). Moreover, the difference in first 5′ss strength between putative TED and non-TED genes tended to be smaller among genes with longer first introns (Extended Data Fig. 2h). These findings suggest that a strong 5′ss may be particularly important for transcription across long first introns, whereas genes carrying both a long first intron and a relatively weak 5′ss are particularly vulnerable to CBP80 depletion (Fig. 1l).

### ZC3H18 is a major CBC effector for transcription elongation

CBC interacts with multiple cofactors to direct nascent transcripts into distinct metabolism pathways.^44–49,53^ We hypothesized that its role in transcription elongation might similarly be mediated by a specific effector. Because long first introns are a characteristic feature of metazoan genes (Extended Data Fig. 3a),^1–3^ we speculated that such an effector, if existed, would likely be metazoan-specific. By analyzing the evolutionary origins of experimentally verified CBC effectors,^46,54^ we identified ZC3H4, ZC3H18, PHAX and FLASH as metazoan-specific candidates (Fig. 2a and Extended Data Fig. 3b). FLASH was excluded from further analysis as it is dedicated to processing replication-dependent histone mRNAs.^55–57^ For ZC3H4, analysis of published POINT-seq data following its acute degradation revealed no apparent global effects on transcription of protein-coding genes (Extended Data Fig. 3c), consistent with previous reports.^53,58–62^

To examine the roles of PHAX and ZC3H18, we generated Flag-degron knock-in cell lines and confirmed their rapid depletion following dTAG-13 treatment (Fig. 2b,c and Extended Data Fig. 3d,e). We then performed TT-seq before and after inducing degradation of either factor (Extended Data Figs. 3f and 4a,b). Acute depletion of PHAX did not lead to a global reduction in nascent RNA production (Extended Data Fig. 3g). In contrast, ZC3H18 degradation for 6 h caused a pronounced decrease in TT-seq signal that became progressively greater toward the TES, with promoter-proximal signal relatively preserved, closely resembling the pattern observed upon CBP80 depletion (Figs. 1c, 2d and Extended Data Fig. 4c).

Using the same TCS-based strategy, we identified 1,215 putative TED genes (10.8% of expressed genes) following ZC3H18 degradation (Fig. 2e and Extended Data Fig. 4d). Among these, 989 (81.4%) displayed an apparent reduction in TT-seq signal in the 3′ region of the first intron relative to its 5′ region (Extended Data Fig. 4e), indicative of impaired transcription elongation across the first intron. Consistent with the analysis following CBP80 degradation, QuantSeq following acute ZC3H18 degradation showed that increased first-intron IPA was detected in 14.0% of TED genes, compared with only 1.7% of non-TED genes (Extended Data Fig. 4f–h). Thus, as observed upon CBP80 degradation, increased first-intron IPA occurred in only a minority of them, supporting a contribution of IPA to transcriptional attenuation in a subset of TED genes rather than as a general explanation for the observed defects.

Across all expressed genes, changes in TCS induced by ZC3H18 degradation were positively correlated with those induced by CBP80 degradation (Spearman *r* = 0.46; Fig. 2f), indicating broadly concordant effects of the two perturbations on transcription elongation. Consistent with this genome-wide relationship, the representative *KCTD1* locus showed highly similar TT-seq signal changes following degradation of either protein (Fig. 2g).

Consistent with CBP80 depletion, regional analysis revealed that the most pronounced reduction in TT-seq signal upon ZC3H18 loss emerged within first introns (Fig. 2h). ZC3H18-sensitive genes were likewise characterized by significantly longer first introns with weaker 5′ss and moderately higher AT content (Fig. 2i–k), together with somewhat shorter, GC-rich first exons (Fig. 2l,m). Thus, acute degradation of ZC3H18 and CBP80 produces highly similar first-intron-centered transcriptional defects and preferentially affects genes with similar genomic features. Together with the established interaction between ZC3H18 and CBC, these findings support ZC3H18 as a major effector of CBC-dependent transcription elongation control.

### ZC3H18 depletion slows down RNAPII elongation within first introns

To obtain an independent, more direct measure of transcription, we performed PRO-seq in control (Cntl) and ZC3H18-degraded cells, with two biological replicates and spike-in normalization for quantitative comparisons (Fig. 3a and Extended Data Fig. 5a,b). Consistent with our TT-seq results, putative TED genes exhibited a reduced PRO-seq signal toward the 3′ end relative to the 5′ end following ZC3H18 degradation (Fig. 3b). Thus, the progressive reduction in TT-seq signal was accompanied by a corresponding reduction in engaged RNAPII occupancy, independently supporting impaired transcriptional progression across these genes.

**Fig. 3:**
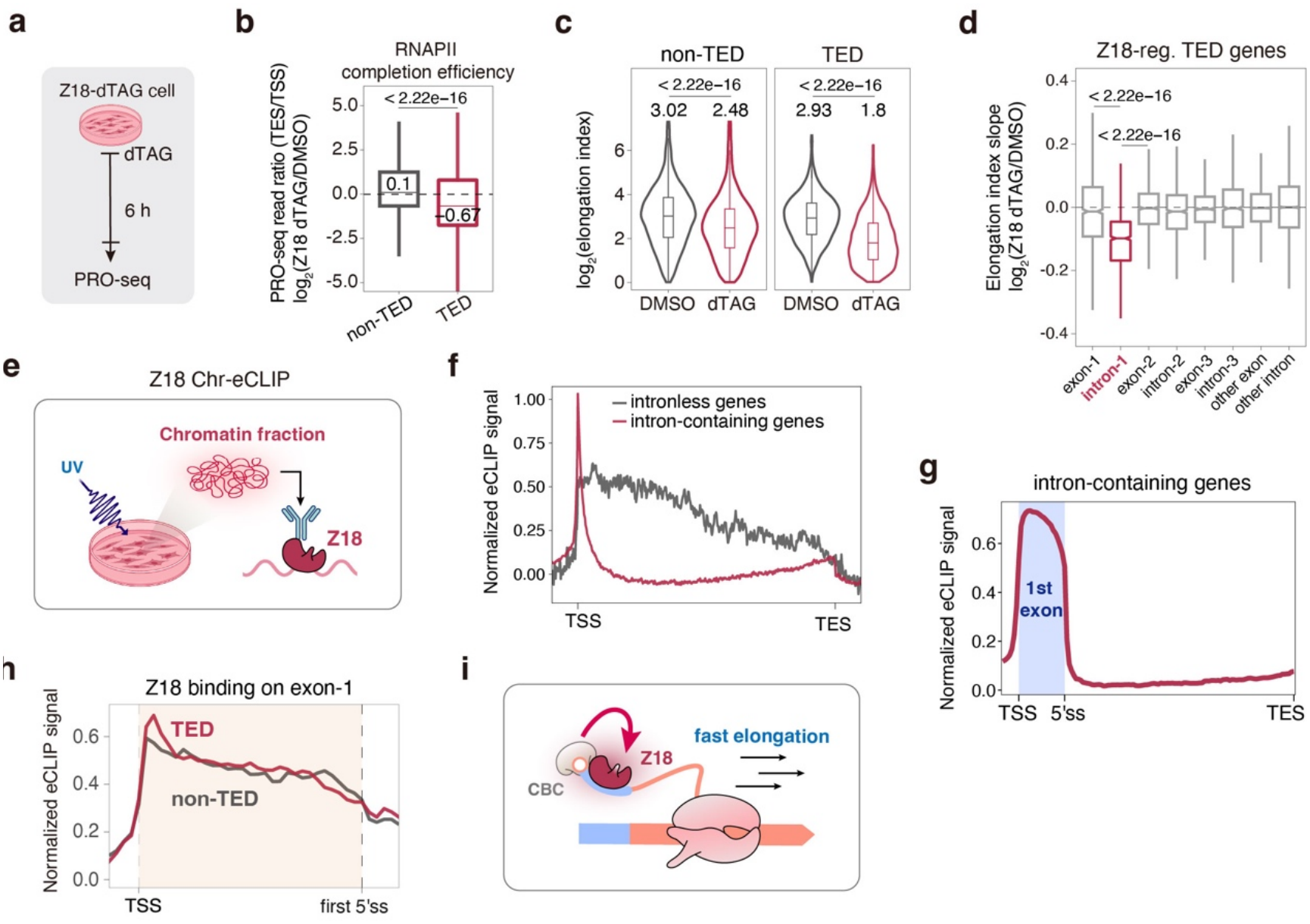
ZC3H18 prevalently binds to the first exon to promote rapid elongation through first introns. **a**, Schematic of the PRO-seq experimental design in ZC3H18-dTAG cells. **b**, Boxplots showing changes in RNAPII completion efficiency, defined as the ratio of PRO-seq signal in the terminal 15% of the gene body to that in the initial 15%, in ZC3H18-regulated TED (n = 1,215) and non-TED genes (n = 3,542) upon ZC3H18 degradation (n = 2 independent biological replicates). Two-tailed Wilcoxon rank-sum test. **c**, Violin plot comparing the elongation index between DMSO- and dTAG-treated conditions separately for TED (n = 1,215) and non-TED genes (n = 3,542). Two-tailed Wilcoxon signed-rank test. **d**, Boxplot showing the slopes of elongation index changes across the indicated regions of TED genes following ZC3H18 degradation. Statistical significance between adjacent regions (two-tailed Wilcoxon rank-sum test): exon-1–intron-1, *P* < 2.22e-16; intron-1–exon-2, *P* < 2.22e-16; exon-2–intron-2, *P* = 0.0059; intron-2–exon-3, *P* = 0.0089; exon-3–intron-3, *P* = 0.42; intron-3–other exons, *P* = 0.56; other exons–other introns, *P* = 0.09. **e**, Schematic of the ZC3H18 eCLIP experimental design using chromatin fractions. **f**, Metagene profiles of normalized ZC3H18 eCLIP signals (log_2_ IP/input) across transcripts from intron-containing and intronless genes using merged data from two independent biological replicates. **g**, Metagene profile of normalized ZC3H18 eCLIP signal (log_2_ IP/Input) across the first exon and the remaining transcript regions of intron-containing genes. **h**, Metagene profiles showing normalized ZC3H18 eCLIP-seq signal (log_2_ IP/Input) across the first exon of TED and non-TED genes**. i**, Schematic diagram depicting that CBC recruits ZC3H18 to the first exon, enabling rapid transcription elongation across first introns.

Among the 1,215 ZC3H18-regulated putative TED genes identified by TT-seq, only 13 (1.1%) and 40 (3.3%) showed defects in transcription initiation and pause release, respectively (Extended Data Fig. 5c,d). These findings indicate that, for the vast majority of affected genes, the predominant transcriptional defect occurs downstream of promoter-proximal events. We therefore designate these genes hereafter as TED genes.

In cells, AT-rich regions, such as introns, are generally transcribed more rapidly than GC-rich regions to help prevent premature termination or arrest.^63^ To investigate how ZC3H18 facilitates productive elongation across long first introns, we estimated the RNAPII elongation index by dividing nascent RNA signal (TT-seq) by transcribing RNAPII density (PRO-seq).^64,65^ Notably, upon ZC3H18 loss, TED genes exhibited a significant reduction in the transcription elongation index (median log_2_ elongation index, 2.93 to 1.8), whereas non-TED genes showed a more modest decrease (3.02 to 2.48) (Fig. 3c). Furthermore, the steepest decline in the elongation index for TED genes was confined to first introns (Fig. 3d). Together, these results indicate that ZC3H18 facilitates transcription by supporting efficient RNAPII elongation across first introns.

Interestingly, for 57.3% of the TED genes with a reduced elongation index in the first intron, a clear decrease of PRO-seq signal became apparent only in downstream regions (Extended Data Fig. 5e). This suggests that a reduced elongation index within the first intron does not always trigger an immediate loss of RNAPII occupancy. However, the elongation index remained reduced across downstream introns (Extended Data Fig. 5f). These data suggest that early transcriptional defects can persist beyond the first intron and induce subsequent reduction in engaged RNAPII in distal gene regions. Whether this persistence reflects altered RNAPII processivity, defective recruitment of elongation factors, or other mechanisms remains to be determined.

Collectively, these results support a model in which the first intron represents an early site of transcriptional vulnerability, where elongation defects, once established, may persist during subsequent transcription, extending into downstream regions and culminating in transcriptional attenuation and RNAPII loss.

### ZC3H18 is co-transcriptionally loaded onto the first exon of mRNAs

To determine whether ZC3H18 directly participates in early transcription elongation, we examined its binding to nascent transcripts by performing eCLIP-seq using a Flag antibody in the chromatin fraction of ZC3H18-dTAG cells, with two biological replicates (Fig. 3e and Extended Data Fig. 6a). ZC3H18 binding profiles were highly reproducible between replicates (Extended Data Fig. 6b).

ZC3H18 binding peaks were defined based on enrichment in Flag immunoprecipitation (IP) relative to input (log_2_ FC ≥ 2, *P* < 0.05). Genomic annotation revealed that the vast majority (90.5%) of ZC3H18 peaks were localized to protein-coding genes (Extended Data Fig. 6c). Consistent with its CBC-dependent recruitment, ZC3H18 binding was widespread, with significant occupancy detected on 70.8% of expressed protein-coding genes (FPKM ≥1) (Extended Data Fig. 6d). Notably, while ZC3H18 bound transcripts derived from both intron-containing and intronless genes, its binding was markedly stronger on intron-containing transcripts (Fig. 3f).

Metagene analysis demonstrated that ZC3H18 binding was predominantly enriched at the 5′ end of mRNAs (Extended Data Fig. 6e). Inspection of both the global profile and individual gene tracks further pinpointed this enrichment to the first exon, with a 5′ bias (Fig. 3g and Extended Data Fig. 6f,g). Consistent with this observation, 38.4% of ZC3H18 binding peak summits fell within the first one-fifth of the first exon (Extended Data Fig. 6h). Among ZC3H18-bound first exons, 45.4% contained multiple peaks (n ≥ 2) (Extended Data Fig. 6i), indicating that ZC3H18 can bind at multiple positions within the same first exon. No significant binding motif was identified (data not shown), arguing against a strong intrinsic sequence preference for ZC3H18 binding.

Analysis of junction reads revealed that 53.9% of those mapping to the first exon spanned the first exon-intron junctions (Extended Data Fig. 6j), consistent with co-transcriptional loading of ZC3H18 onto nascent transcripts. Notably, ZC3H18 binding at the first exon was comparable between TED and non-TED genes (Fig. 3h), indicating that preferential transcriptional sensitivity of TED genes is unlikely to result from selective ZC3H18 recruitment. Together with the direct interaction between ZC3H18 and CBC,^46^ these findings support a model in which CBC recruits ZC3H18 broadly to nascent transcripts shortly after transcription initiation (Fig. 3i).

### ZC3H18 broadly interacts with the spliceosome

How does ZC3H18 facilitate transcription elongation through first introns? To investigate the underlying mechanism, we characterized the ZC3H18 interactome by Flag immunoprecipitation (IP) followed by mass spectrometry (MS) in ZC3H18-dTAG cells in the presence or absence of RNase A, using dTAG-13-treated cells as negative controls.

We identified 154 and 349 reproducible ZC3H18 interactors in RNase A-treated and untreated samples, respectively (Fig. 4a,b; Datasets 1 and 2). Both interactomes were strongly enriched for splicing factors, with relatively few transcription-related factors. Specifically, the RNase A-treated and untreated datasets contained 79 and 120 splicing-related factors, respectively, compared with only 6 and 8 transcription-related factors. Of these interactors, 104 were shared between the two datasets (Fig. 4c), defining a set of RNase-resistant ZC3H18 interactors that included known partners such as CBC and NEXT components.^47,49^

**Fig. 4:**
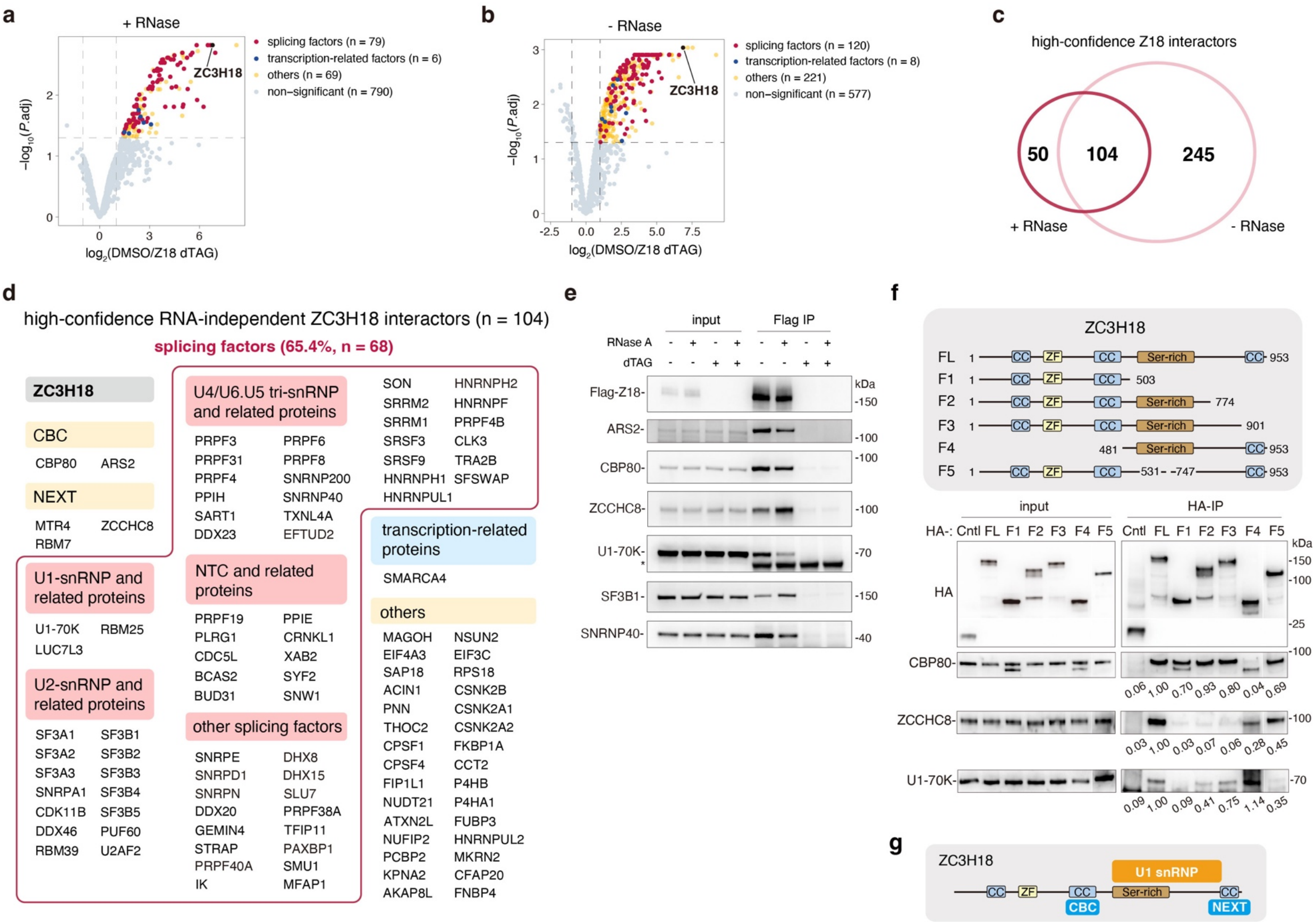
ZC3H18 broadly interacts with the spliceosome and requires its C-terminal domains for U1 interaction. **a**,**b**, Volcano plots showing ZC3H18-associated proteins enriched in DMSO- relative to dTAG-treated samples, as identified by IP-MS in the presence (a) or absence (b) of RNase A treatment (n = 2 biological replicates). LFQ intensities from DMSO- and dTAG-treated samples were used for protein quantitation. Significance was assessed using an empirical Bayes moderated t-test with Benjamini-Hochberg correction. Dashed lines indicate the significance cutoffs (adjusted *P* < 0.05; log_2_(DMSO/dTAG) ≥ 1). See Methods for full criteria. Proteins are colored by functional category. **c**, Venn diagram showing the overlap between high-confidence ZC3H18 interactors identified with and without RNase A treatment. **d**, Overview of the 104 high-confidence ZC3H18 interactors shared between RNase A-treated and untreated IP-MS experiments, grouped by functional category. **e**, Flag IP–WB showing the interactions of ZC3H18 with CBC, NEXT, and splicing factors in ZC3H18-dTAG cells treated with dTAG-13 or DMSO for 6 h, with or without RNase A treatment. An asterisk indicates a nonspecific band. A representative blot from two independent biological replicates is shown. **f**, Top, schematic depiction of the full-length ZC3H18 (FL) and F1-F5 fragments. The dashed line indicates the deleted region. Key domains are abbreviated as follows: CC, coiled coil; ZF, zinc finger; Ser-rich, serine-rich region. All constructs were N-terminally fused to HA. Bottom, western blotting showing the indicated proteins co-precipitated with HA-ZC3H18 FL or its fragments in the absence of RNase A. Mean normalized intensities are shown below each lane (normalized to the corresponding bait; n = 2 biological replicates). A representative blot is shown. **g**, Schematic diagram summarizing the ZC3H18 domains required for its interactions with U1, CBC, and NEXT.

The RNase-resistant ZC3H18 interactors were dominated by spliceosomal components, including the U1, U2, and U4/U6·U5 tri-snRNPs, as well as members of the nineteen and nineteen-related complexes (Fig. 4d). Interactions with representative components of the U1, U2, and U5 snRNPs were independently validated by Flag IP followed by western blotting in the presence and absence of RNase A (Fig. 4e). Consistent with its extensive association with splicing factors, ZC3H18 predominantly localized to nuclear speckles, which are enriched in pre-mRNA splicing factors (Extended Data Fig. 7a,b).^66,67^

### ZC3H18 interacts with U1 via its C-terminal sub-regions

Among ZC3H18 interactors, we focused on U1 for further study based on three considerations. First, genes regulated by CBC/ZC3H18 harbor relatively weak first-intron 5′ss, implicating U1 as a key functional partner. Second, U1 snRNP has been shown to increase RNAPII elongation rate and prevent premature transcription termination.^18,19,23–29^ Third, structural studies have shown physical interaction of U1 with RNAPII and transcription elongation factors.^68,69^ These observations motivated us to investigate whether U1 mediates the elongation function of ZC3H18.

To map the ZC3H18 domain(s) responsible for U1 interaction, we performed co-IP analyses using a series of truncated ZC3H18 fragments (Fig. 4f). Consistent with previous reports,^47^ the N-terminal region (aa 1–480) was required for the interaction with CBC, whereas the C-terminal coiled-coil (CC) domain (aa 901–953) was essential for NEXT binding (Fig. 4f). Notably, the interaction with U1 was independent of the N-terminal region but required the C-terminal portion of ZC3H18, which encompasses a serine-rich region, an intervening loop, and the terminal CC domain. Deletion of the serine-rich region or the intervening loop, but not the C-terminal coiled-coil (CC) domain, markedly reduced U1 interaction, indicating that both regions make important contributions to the ZC3H18-U1 interaction (Fig. 4f). Thus, ZC3H18 engages CBC predominantly through its N-terminal region, whereas U1 interaction is mediated by multiple elements within its C-terminal region (Fig. 4g).

### ZC3H18 promotes U1 engagement at suboptimal first 5′ss

To examine whether ZC3H18-dependent transcription elongation is functionally linked to U1, we assessed the sensitivity of ZC3H18-regulated TED genes to U1 inhibition. Analysis of published datasets showed that 82.8% of TED genes upon ZC3H18 loss also exhibited reduced TCS following U1 inhibition via an antisense morpholino oligonucleotide (AMO) (Fig. 5a).^60^ Representative ChrRNA-seq and TT-seq tracks for *ADSS2* showed a similar transcriptional defect following U1 inhibition and ZC3H18 degradation, respectively (Extended Data Fig. 8a). These observations raised the possibility that ZC3H18-dependent elongation involves U1 engagement at the first 5′ss. In support of this hypothesis, efficient steric blockade of the first 5′ss in two exemplified ZC3H18-regulated genes (*GTF2E1* and *SH3D19*) using an antisense oligonucleotide (ASO) led to a marked reduction in downstream RNA abundance, while RNA levels at the first exon-intron region were elevated or unchanged, as measured by RT-qPCR (Extended Data Fig. 8b–f). In contrast, a non-targeting control ASO had no such effect. This pattern closely resembled the elongation defects observed upon ZC3H18 depletion.

**Fig. 5:**
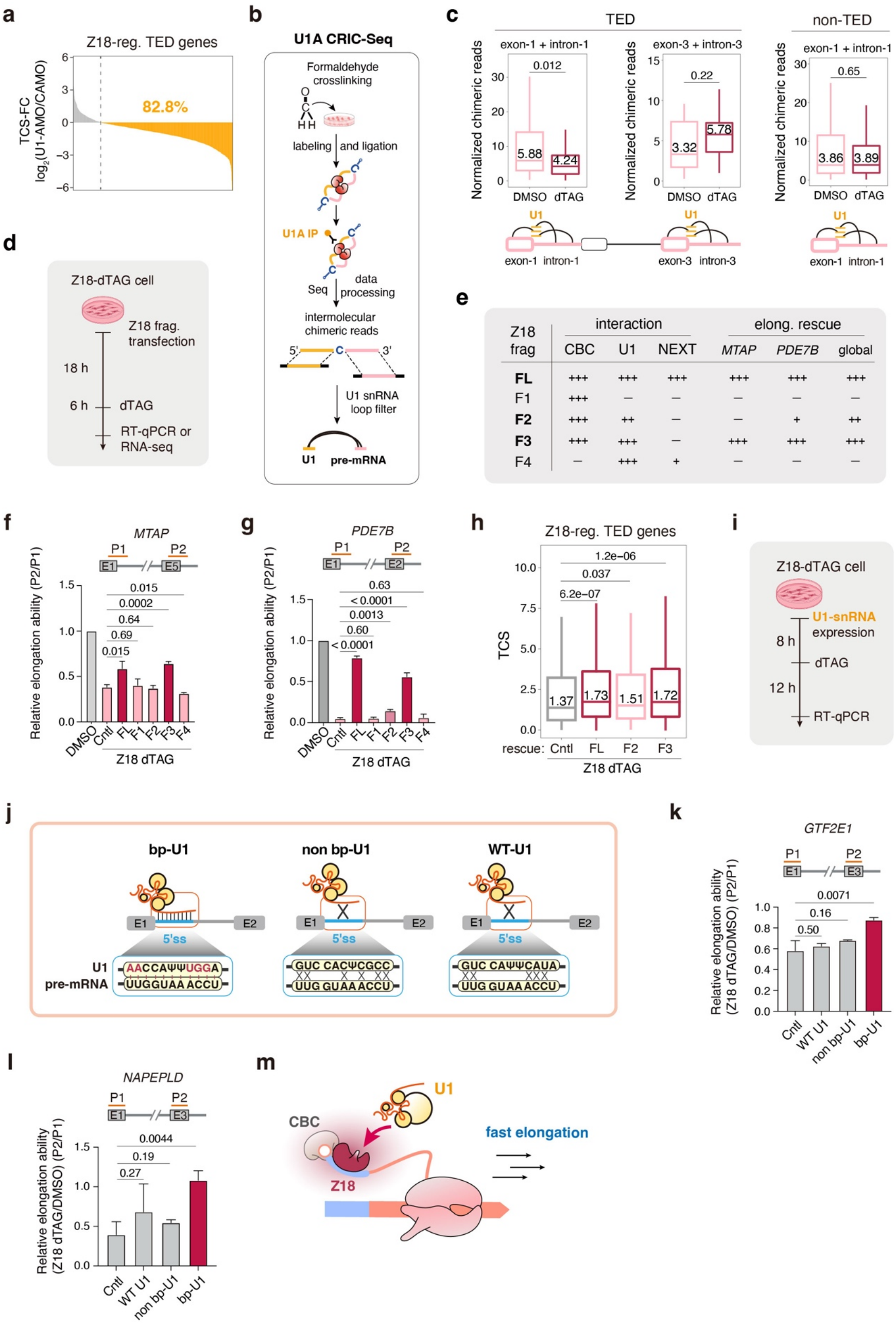
ZC3H18 facilitates U1 engagement at suboptimal first 5′ss to promote efficient transcription elongation. **a**, Log_2_ fold change of TCS in ZC3H18-regulated TED genes upon U1 inhibition. The orange area indicates the genes showing reduced TCS following U1-AMO treatment (data from Estell et al.; n = 2 independent biological replicates).^60^ **b**, Schematic of the U1A CRIC-seq experimental design. **c**, Boxplots comparing the normalized frequency of U1–mRNA intermolecular chimeric reads across the indicated regions in ZC3H18-dTAG cells treated with dTAG-13 or DMSO (n = 3 independent biological replicates). Two-tailed Wilcoxon rank-sum test. **d**, Schematic of the experimental workflow for the rescue assay in ZC3H18-dTAG cells. **e**, Schematic summary of the binding abilities (Fig. 4f) and transcription elongation rescue activities (f–h) of FL ZC3H18 and its truncated fragments. Quantified values between control and FL ZC3H18 were divided into three equal intervals and scored as weak (+), intermediate (++), or strong (+++); − indicates no detectable binding or rescue. **f**,**g**, Top, diagram indicating the locations of PCR products (P1 and P2, orange). The P2/P1 ratio was used to quantify transcriptional elongation. Bottom, RT-qPCR analysis of the P2/P1 ratio, normalized to DMSO, for *MTAP* (f) and *PDE7B* (g) upon overexpression of the indicated constructs in ZC3H18-depleted cells. Mean ± SD, n = 3. Two-tailed t test. **h**, Boxplot showing TCS values for ZC3H18-regulated TED genes upon overexpression of the indicated constructs in ZC3H18-depleted cells, determined by RNA-seq from two independent biological replicates. Two-tailed Wilcoxon signed-rank test. **i**, Schematic of the U1 mutant rescue assay workflow in ZC3H18-dTAG cells. **j**, Schematic showing the U1 snRNAs used in (k) and (l), with *GTF2E1* shown as an example. **k** and **l**, Top, diagram indicating the locations of PCR products (P1 and P2, orange). Bottom, RT-qPCR analysis of the P2/P1 ratio of *GTF2E1* (k) and *NAPEPLD* (l) upon overexpression of the indicated U1 snRNAs in ZC3H18-depleted cells. Mean ± SD, n = 3. Two-tailed t test. **m**, Model illustrating how ZC3H18-mediated U1 snRNP recruitment promotes transcription elongation through long first introns.

To examine whether ZC3H18 affects U1 recruitment to the first 5′ss, we performed U1A capture RIC-seq (CRIC-seq),^70^ which detects U1-mediated RNA-RNA interactions, in Cntl and ZC3H18-depleted cells in triplicate (Fig. 5b and Extended Data Fig. 9a–c). We specifically analyzed chimeric reads linking U1 snRNA to the first exon and first intron (first EI) region, using them as a proxy for U1 engagement at the first 5′ss. Genes exhibiting reduced U1-first EI interactions upon ZC3H18 loss were characterized by longer, more AT-rich first introns and weaker 5′ss, resembling the features associated with ZC3H18-regulated first introns (Extended Data Fig. 9d– f). Notably, ZC3H18 depletion caused a significant reduction in U1-first EI interactions specifically in TED genes, whereas non-TED genes showed no such change (Fig. 5c). In contrast, U1 interaction with downstream (for example, third) EI regions within the same TED genes was largely unaffected (Fig. 5c). These data indicate that ZC3H18 loss preferentially reduces U1 engagement at the first 5′ss of TED genes.

### ZC3H18-mediated U1 recruitment is important for transcription elongation through long first introns

We next asked whether ZC3H18-dependent recruitment of U1 is functionally important for transcription elongation. To address this, we carried out two sets of rescue experiments. We first expressed ZC3H18 fragments with varying U1-interaction capacities in ZC3H18-depleted cells (Fig. 5d and Extended Data Fig. 9g), and examined their abilities to rescue elongation defects (Fig. 5e). As expected, full-length (FL) ZC3H18 robustly restored elongation of two representative genes, *MTAP* and *PDE7B* (Fig. 5e–g). In contrast, neither F1, which retains CBC interaction but lacks U1 binding, nor F4, which interacts with U1 but not CBC, rescued the elongation defect (Fig. 5e–g), indicating that both CBC and U1 interactions are required for efficient ZC3H18-dependent elongation. Consistently, F3, which retains both interactions, restored elongation to a level comparable to FL ZC3H18, whereas F2, which preserves CBC interaction but exhibits reduced U1 binding, conferred only partial rescue (Fig. 5e–g). Importantly, these domain-dependent effects were recapitulated genome-wide by RNA-seq analysis, with F3 matching the rescue achieved by FL ZC3H18 and F2 showing intermediate activity (Fig. 5e,h and Extended Data Fig. 9h).

We next performed rescue experiments using overexpressed mutant U1 snRNAs engineered to base-pair perfectly with the weak first 5′ss of selected TED genes (Fig. 5i,j and Extended Data Fig. 9i). Significantly, overexpression of the corresponding complementary U1 snRNA mutant (bp-U1), but not a non-complementary U1 mutant (non-bp-U1) or the wild-type U1 (WT-U1) snRNA, restored downstream RNA abundance relative to the TSS-proximal region of *GTF2E1* and *NAPEPLD* in ZC3H18-depleted cells (Fig. 5k,l). These data indicate that strengthening U1 base pairing at non-optimal first 5′ss can bypass the requirement for ZC3H18 in transcription elongation. Together with the preceding results, these data suggest that efficient U1 engagement at the first 5′ss constitutes an early elongation checkpoint, with the CBC–ZC3H18–U1 axis facilitating RNAPII progression through long first introns by promoting U1 engagement at suboptimal 5′ss (Fig. 5m).

### The CBC-ZC3H18-U1 axis ensures splicing of first introns

Given the established role of ZC3H18 in U1 recruitment, we asked whether it also contributes to pre-mRNA splicing. To test this, we depleted ZC3H18 and performed rRNA-depleted RNA-seq 6 h after dTAG-13 treatment (Fig. 6a and Extended Data Fig. 10a,b). Analysis using IRFinder revealed that ZC3H18 depletion led to widespread changes in intron retention. Specifically, 2,445 introns showed increased retention and 1,595 showed decreased retention (Fig. 6b). Notably, 72.8% of the introns with increased retention were first introns (Fig. 6c), consistent with the preferential effect of ZC3H18 on U1 engagement at first 5′ss.

**Fig. 6:**
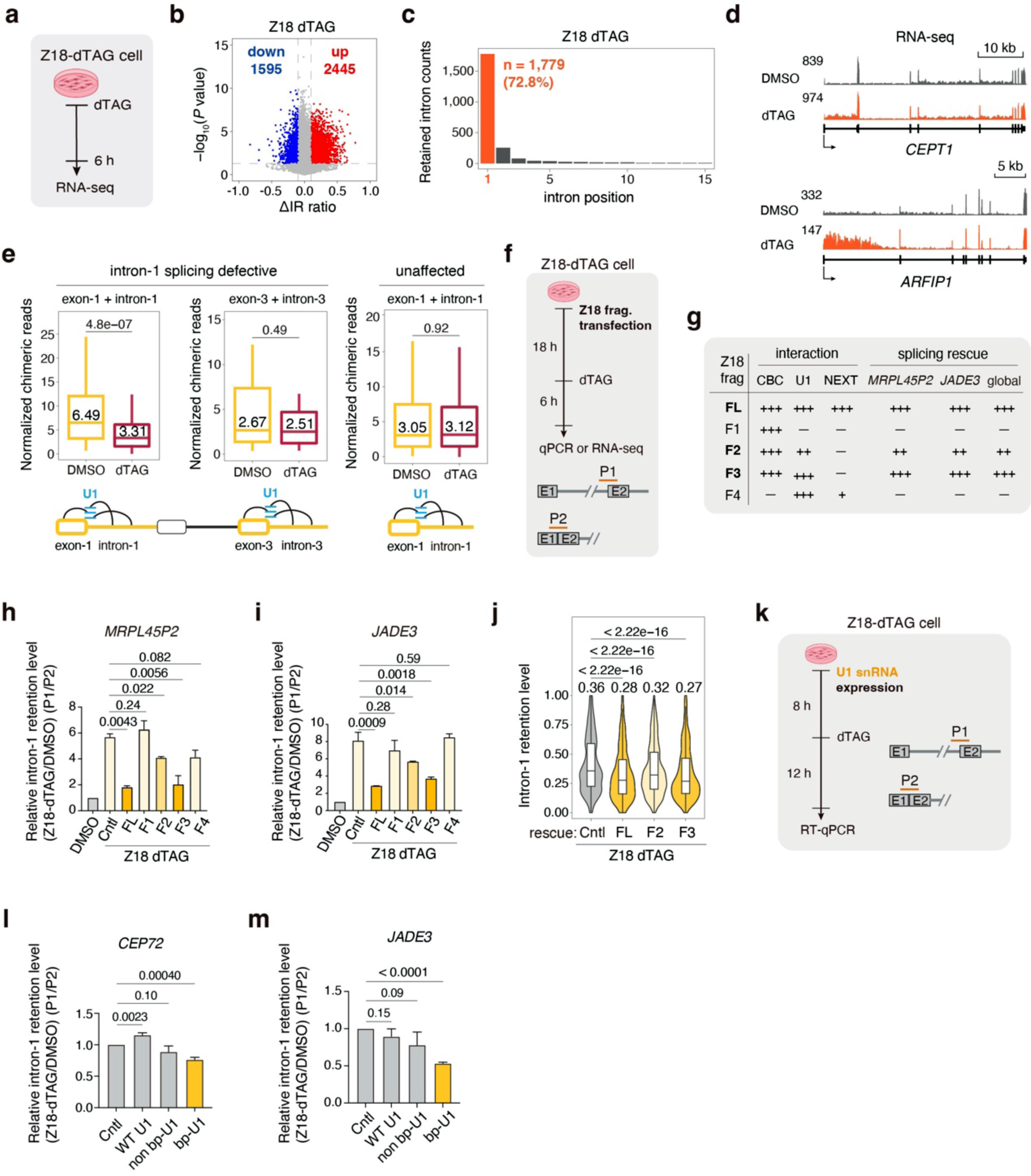
CBP80 and ZC3H18 co-regulate the splicing of long first introns with weak 5′ss. **a**, Schematic of the experimental workflow for RNA-seq analysis of rRNA-depleted RNAs following ZC3H18 degradation. **b**, Volcano plot showing changes in intron retention (ΔIR ratio) in ZC3H18-dTAG cells treated with dTAG-13 for 6 h relative to DMSO (n = 2 independent biological replicates). Introns with an absolute ΔIR ratio ≥ 0.1 and *P* < 0.05 were considered significantly changed. **c**, Bar plot showing the distribution of retained introns according to their positions within genes. **d**, RNA-seq signals at *CEPT1* and *ARFIP1* loci, showing first-intron retention in ZC3H18-dTAG cells treated with DMSO or dTAG-13 for 6 h. **e**, Boxplots showing the normalized frequency of U1-mRNA intermolecular chimeric reads across the indicated regions in ZC3H18-dTAG cells treated with dTAG-13 or DMSO (n = 3 independent biological replicates). Two-tailed Wilcoxon rank-sum test. **f**, Top, schematic of the experimental workflow for the rescue assay in ZC3H18-dTAG cells. Bottom, diagram indicating the locations of PCR products (P1 and P2, orange). The P1/P2 ratio serves as a metric of intron retention. **g**, Schematic summarizing the abilities of the indicated ZC3H18 fragments to rescue defective first-intron splicing, scored as in Fig. 5e. **h**,**i**, RT-qPCR analysis of the P1/P2 ratio, normalized to DMSO, for *MRPL45P2* (h) or *JADE3* (i) upon overexpression of the indicated constructs in ZC3H18-depleted cells. Mean ± SD, n = 3. Two-tailed t test. **j**, Boxplot showing first-intron retention (unspliced reads divided by the total of spliced and unspliced reads at the first 3′ss) in genes with defective first-intron splicing upon overexpression of the indicated constructs following ZC3H18 degradation (n = 2 independent biological replicates). Two-tailed Wilcoxon signed-rank test. **k**, Left, schematic of experimental workflow for the U1 rescue assay in ZC3H18-dTAG cells. Right, diagram indicating the locations of PCR products as in (f). **l**,**m**, RT-qPCR analysis of relative first-intron retention levels for *CEP72* (l) and *JADE3* (m) upon overexpression of the indicated U1 snRNAs in ZC3H18-depleted cells. Mean ± SD, n = 3. Two-tailed t test.

Among these retained first introns, some (e.g., *CEPT1*) displayed signal accumulation across the entire intron, indicative of *bona fide* splicing defects, whereas others (e.g., *ARFIP1*) showed accumulation primarily in the 5′ portion, more consistent with impaired transcription elongation than with a primary splicing defect (Fig. 6d). To identify *bona fide* splicing-defective first introns, we required an increased ratio of intron-exon junction reads to exon-exon junction reads at first 3′ss (Extended Data Fig. 10c). Applying this criterion, we still identified 1,285 first introns with clear splicing defects at 6 h after ZC3H18 degradation (Extended Data Fig. 10d), supporting a role for ZC3H18 in first-intron splicing. This conclusion was further supported by poly(A) RNA-seq after 12 h of ZC3H18 depletion (Extended Data Fig. 10e–h), which revealed widespread first-intron retention (Extended Data Fig. 10h).

Consistent with CBC-dependent ZC3H18 recruitment, CBP80 degradation similarly induced widespread first-intron retention (Extended Data Fig. 11a–f). Notably, intron-retention profiles were positively correlated between ZC3H18- and CBP80-depleted cells (Spearman *r* = 0.4) (Extended Data Fig. 11g), and this concordance was also evident at individual introns (e.g., *RACGAP1*) (Extended Data Fig. 11h).

Genes with first-intron splicing co-regulated by CBP80 and ZC3H18 share several features with transcriptionally regulated genes, including a short, GC-rich first exon and a long first intron with weak 5′ss and slightly higher AT content (Extended Data Fig. 11i–m). Consistent with a role for ZC3H18 in U1 recruitment, U1A CRIC-seq suggested that ZC3H18 depletion led to a preferential reduction in U1 engagement at first 5′ss in genes with first-intron splicing defects (Fig. 6e). In rescue experiments, ZC3H18 FL and F3 efficiently rescued first-intron splicing, while F2 displayed partial rescue activity; fragments unable to bind CBC (F4) or U1 (F1) failed (Fig. 6f–j). Furthermore, overexpression of an engineered U1 snRNA perfectly complementary to the first 5′ss reduced intron retention in *CEP72* and *JADE3* genes (Fig. 6k–m), providing functional evidence that efficient U1 engagement can restore splicing when ZC3H18 is compromised. These data indicate that the CBC-ZC3H18-U1 axis promotes splicing of long first introns harboring suboptimal 5′ss by facilitating U1 engagement.

### Evidence that transcription and splicing display distinct sensitivities to disruption of the CBC-ZC3H18-U1 axis

The CBC-ZC3H18-U1 axis promotes both transcription elongation and splicing through U1 engagement at the first 5′ss. While U1 has known splicing-independent roles in elongation and we observed reduced RNAPII elongation upon disruption of this axis, it remained possible that elongation defects were secondary to splicing failure.^18–29,71^ If true, transcription-defective (Td) and splicing-defective (Sd) genes would be expected to overlap extensively. However, we observed only limited overlap between first-intron Td and Sd genes co-regulated by CBP80 and ZC3H18 (Fig. 7a), suggesting that transcription elongation and splicing display distinct sensitivities to disruption of the CBC–ZC3H18–U1 axis.

**Fig. 7:**
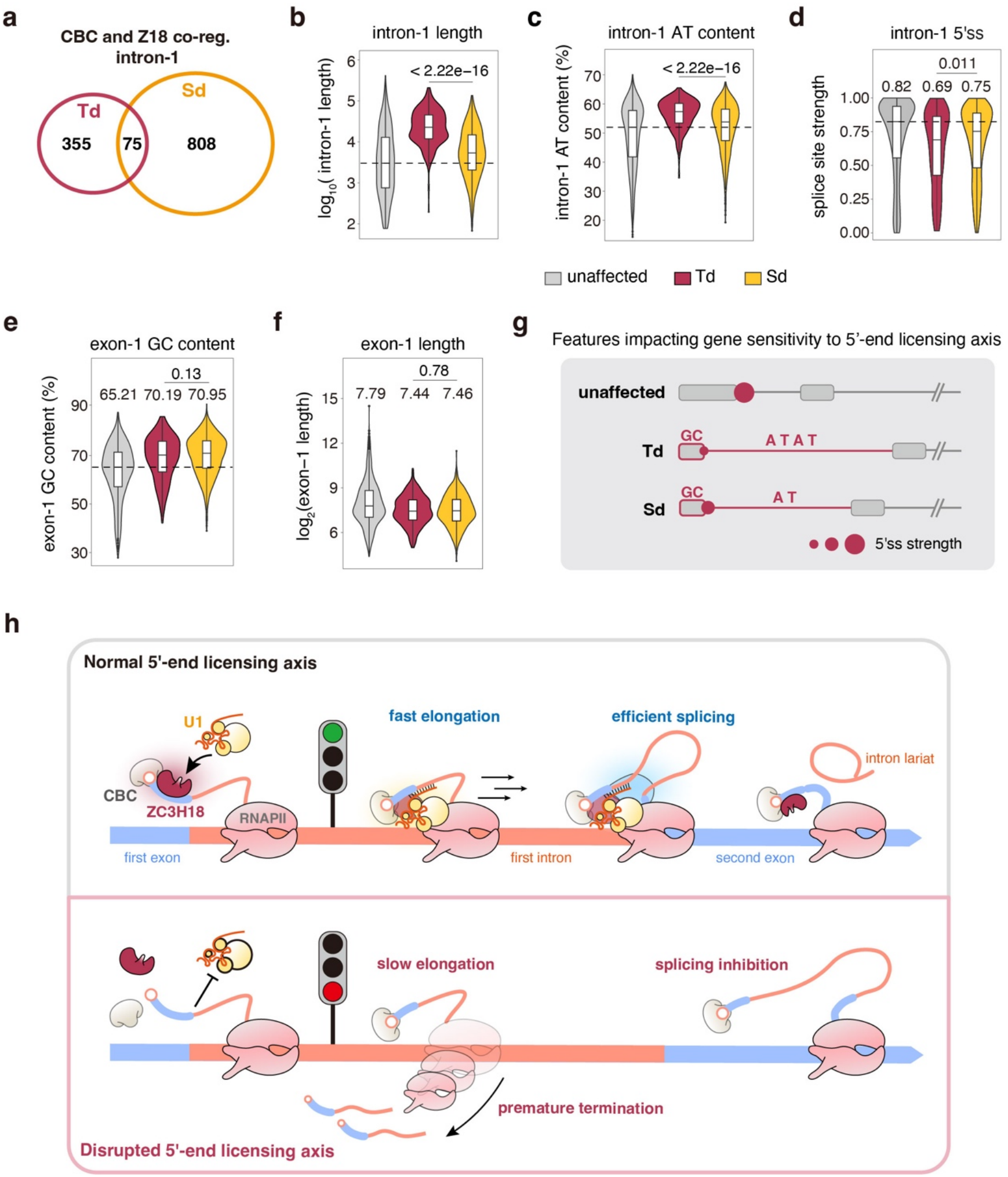
The CBP80-ZC3H18-U1 axis licenses transcription and splicing across long first introns. **a**, Venn diagram showing the overlap between genes co-regulated by CBP80 and ZC3H18 that exhibit first-intron transcription elongation defects (Td) and those that exhibit first-intron splicing defects (Sd). **b**–**f**, Violin plots comparing the intron-1 length (b), intron-1 AT content (c), intron-1 5′ss strength (d), exon-1 GC content (e) and exon-1 length (f) among unaffected, Td and Sd genes co-regulated by CBP80 and ZC3H18. Two-tailed Wilcoxon rank-sum test for b–f. **g**, Schematic diagram depicting the characteristic features associating with the impact of the effects of the CBC-ZC3H18-U1 axis on transcription elongation and splicing of first introns. **h**, Model illustrating how the CBC-ZC3H18-U1 axis licenses transcription elongation and splicing across the first intron. CBC recruits ZC3H18 to the first exon of nascent transcripts, where ZC3H18 promotes U1 engagement at the first 5′ss, thereby facilitating both transcription elongation and splicing across the first intron. Disruption of this axis impairs RNAPII elongation within long first introns, leading to transcriptional attenuation that can be accompanied by premature termination, and also causes first-intron splicing defects.

To examine whether these differential responses were associated with specific gene features, we compared the genomic features of Td and Sd genes (Fig. 7b–g). Although Td and Sd genes shared several features relative to unaffected genes, Td genes contained substantially longer first introns, together with higher first-intron AT content and moderately weaker first 5′ss than Sd genes (Fig. 7b–d). Thus, transcriptional defects were preferentially associated with more extreme first-intron features, whereas splicing defects were observed in genes with comparatively less extreme features (Fig. 7g).

## Discussion

Long first introns of metazoan genes impose intrinsic challenges to gene expression by impeding transcription elongation and complicating splicing.^1–3,9–14^ Here, we uncover a 5′-end licensing mechanism, mediated by the CBC-ZC3H18-U1 axis, which facilitates U1 engagement at the first 5′ss, thereby supporting productive transcription elongation and efficient splicing across long first introns. This mechanism helps overcome the dual challenges posed by long first introns.

Our data support a model in which ZC3H18 is loaded onto the first exon of intron-containing genes by CBC early in transcription, where it engages U1 at suboptimal first 5′ss. On one hand, the CBC–ZC3H18–U1 axis promotes productive transcription elongation across exceptionally long first introns with moderately high AT content.

On the other hand, once RNAPII reaches the 3′ss of the first intron, the same axis further promotes splicing of long first introns harboring comparatively less extreme features. Accordingly, disruption of this axis slows RNAPII progression within challenging first introns, resulting in premature termination or transcriptional attenuation, and causes first-intron splicing defects (Fig. 7h).

An unexpected finding of our study is that first-exon length and nucleotide composition are also associated with transcription elongation defects upon disruption of the CBC–ZC3H18–U1 axis. The mechanistic basis of this association remains unclear. One possibility is that the high GC content of short first exons may influence local RNA structure and thereby affect early U1 engagement. Alternatively, first-exon length may influence the transcriptional context in which RNAPII encounters the first 5′ss, such that rapid and efficient U1 recruitment becomes particularly important when this interval is short. How these first-exon features relate to ZC3H18-dependent U1 recruitment and transcription elongation will require further investigation.

Based on previous studies and our work here,^29^ we propose that U1 engagement at the first 5′ss constitutes an early transcription elongation checkpoint, where the CBC-ZC3H18-U1 axis licenses RNAPII to traverse long first introns with suboptimal 5′ss. Recent structural studies indicate that U1 travels with RNAPII and engages the elongation factor SPT6, thereby facilitating its incorporation into the elongation complex.^68,69^ This may provide a plausible direct mechanism by which U1 enhances transcription elongation, especially across long introns.

The CBC-ZC3H18-U1 axis may also provide a mechanistic framework for distinguishing productive transcription of protein-coding genes from pervasive and antisense transcription. On one hand, upon capping of nascent pre-mRNAs, CBC recruits ZC3H18, which in turn promotes U1 recruitment. On the other hand, U1 may reciprocally stabilize ZC3H18 association with nascent transcripts, consistent with its stronger binding to transcripts derived from intron-containing genes (Fig. 3f). Such reciprocal reinforcement could favor productive messenger RNP assembly and thereby limit access of ZC3H4, a core component of the restrictor complex that promotes early transcription termination.^58–60^ In contrast, pervasive and antisense transcripts typically lack functional 5′ss and therefore fail to recruit U1, thereby potentially limiting U1-dependent stabilization of ZC3H18 association and rendering these transcripts more susceptible to restrictor-mediated termination.^19,23,58–60^ In agreement with this view, premature transcription termination events induced by U1 inhibition can be partially suppressed by ZC3H4 depletion.^59^ Notably, like ZC3H4, ZC3H18 also links CBC to the NEXT-exosome machinery.^48,49^ This raises the possibility that, when productive U1 engagement fails, ZC3H18 may channel prematurely terminated transcripts toward nuclear RNA degradation, thereby coupling early transcriptional surveillance with RNA quality control.

In summary, our findings establish the CBC–ZC3H18–U1 axis as a 5′-end licensing mechanism that couples RNA capping to transcriptional robustness and splicing fidelity, thereby supporting efficient expression of genes with long first introns. This mechanism provides a conceptual framework for understanding how early RNA processing events help sustain productive transcription and accurate splicing across complex metazoan gene architectures.

## Methods

### Cell culture

HeLa cells were cultured in DMEM supplemented with 10% FBS and 1% penicillin/streptomycin at 37 ^0^C in a humidified atmosphere containing 5% CO2. All cultures were routinely tested for mycoplasma contamination.

### Plasmids

For generation of the ZC3H18-FKBP knock-in (KI) donor, a sequence encoding puromycin-T2A-FKBP12F36V-3×Flag, flanked by ∼800-bp homology arms specific to the ZC3H18 locus, was inserted into pcDNA3. Similar strategies were used to generate the CBP80-FKBP and PHAX-FKBP knock-in donors. For expression of full-length (FL) HA-ZC3H18 or its fragments, the corresponding sequences were cloned into pcDNA3.1. Engineered U1 snRNA expression plasmids designed to be fully complementary to the first 5′ splice site (5′ss) of the target genes were generated by mutagenesis using the KOD-Plus Mutagenesis Kit. sgRNA sequences and cloning primers are listed in Supplemental Tables 6 and 7, respectively.

### dTAG cell line construction

To establish CBP80-, ZC3H18-, and PHAX-dTAG knock-in HeLa cell lines, cells were co-transfected with a pX330 plasmid expressing a target-specific sgRNA and the corresponding donor plasmid. After 24 h, cells were expanded into 10-cm dishes.

Puromycin selection (1 µg/mL) was initiated 48 h after transfection, and the medium was replaced every 2 days. Puromycin-resistant colonies were transferred to 96-well plates for expansion. Correct knock-in clones were verified by western blotting and PCR analysis.

### DNA transfection and ASO delivery

DNA transfection and ASO delivery were performed using Lipofectamine 2000 and Lipofectamine RNAiMAX, respectively, according to the manufacturers’ protocols. Steric-blocking ASOs were fully modified with 2′-O-methyl and phosphorothioate modifications. Gapmer ASOs contained a fully phosphorothioated backbone and five 2′-O-methoxyethyl nucleotides at each end. ASO sequences are provided in Supplemental Table 6.

### RNA isolation, reverse transcription, and PCR analysis

Total RNA was isolated using TRIzol reagent according to the manufacturer’s instructions. cDNA was synthesized from 1 µg RNA using random primers and the HiScript II 1st Strand cDNA Synthesis Kit (Vazyme). Quantitative PCR was performed using SYBR qPCR SuperMix (Novoprotein). Primer sequences are listed in Supplemental Table 7.

### Immunofluorescence

HeLa cells were fixed with 4% paraformaldehyde (PFA) for 15 min, washed three times with 1× PBS, and permeabilized with 0.1% Triton X-100 in 1× PBS for 15 min. Cells were incubated with primary antibodies against ZC3H18 (1:1,000) or SON (1:1,000) for 1 h at room temperature, washed three times with 1× PBS, and incubated with secondary antibody (1:1,000) in blocking buffer (1× PBS, 0.1% Triton X-100, and 2 mg/mL BSA) for 1 h at room temperature. Cells were then washed three times with 1× PBS for 10 min each and stained with DAPI. Confocal images were acquired on a Leica TCS SP8 WLL microscope equipped with a 63×/1.40 oil-immersion objective using Type F immersion liquid and LAS X software (Leica). Immunofluorescence experiments were performed in three independent biological replicates.

Images were analyzed in Fiji. DAPI and SON signals were used to define nuclei and nuclear speckles, respectively. For each nucleus, ZC3H18 signal density was measured in five equal-sized ROIs within SON-positive nuclear speckles and five equal-sized ROIs in the surrounding nucleoplasm. Within each replicate, the mean signal density was calculated for each compartment across 40 nuclei from multiple randomly selected fields, and the resulting per-replicate means were used for statistical analysis (n = 3 independent biological replicates). Data are shown as mean ± SD; significance was assessed by a two-tailed paired t test.

### Protein immunoprecipitations and mass spectrometry

10^6^ ZC3H18-dTAG cells, treated with DMSO or dTAG-13 for 6 h, were resuspended in lysis buffer (20 mM Tris-HCl, pH 7.4; 150 mM NaCl; 2 mM EDTA, pH 8.0; 0.1% Triton X-100; 1 mM DTT; and 1 mM PMSF). Cell suspensions were sonicated on ice (SCIENTZ JY92-IIN; 20% power; eight 1-s pulses with 9-s intervals) and centrifuged at 4 ^0^C (13,000 rpm, 15 min). The clarified lysates were either treated with RNase A for 20 min at 30 ^0^C or left untreated, and then incubated overnight at 4 ^0^C with antibody-crosslinked beads. Beads were washed four times with lysis buffer, and bead-bound proteins were subjected to on-bead tryptic digestion. The resulting peptides were analyzed by nanoflow reversed-phase liquid chromatography-tandem mass spectrometry (LC-MS/MS) at Shanghai Applied Protein Technology Co., Ltd.

Mass spectrometry was performed on two independent biological replicates per condition (with or without RNase A treatment). Western blot validation was performed in two independent biological replicates for both conditions.

### MS data analysis

Raw data were searched with MaxQuant 1.6.14 (trypsin; carbamidomethyl (C) fixed; oxidation (M) and acetyl (protein N-terminus) variable; two missed cleavages; 20 ppm precursor and 0.1 Da fragment tolerance; 1% FDR). Further data analysis was performed in R. LFQ intensities were used for protein quantitation. Proteins with fewer than two razor/unique peptides in either of the two DMSO replicates or fewer than two valid LFQ intensities across the four samples were excluded from further analysis. Missing LFQ intensities in the control samples were imputed with values close to the baseline. Data imputation was performed with values from a standard normal distribution with a mean of the 5% quantile of the combined log10-transformed LFQ intensity and a standard deviation of 0.1. For the identification of significantly enriched proteins, mean log2 transformed protein ratios were calculated from the two replicate experiments. Differential enrichment was assessed using the limma empirical Bayes moderated t-test followed by Benjamini-Hochberg correction. Protein groups with log_2_(DMSO/dTAG) ≥ 1 and an adjusted *P* value < 0.05 were considered significantly enriched in DMSO-treated samples relative to dTAG-treated samples.

### eCLIP-seq and data analysis

eCLIP was performed in two biological replicates. For each replicate, 6 × 10^7^ ZC3H18-dTAG cells were UV-crosslinked at a constant energy of 400 mJ/cm^2^. Cells were collected by scraping and centrifuged at 2,000 rpm for 5 min at 4 ^0^C. Chromatin fractions were isolated by resuspending the cell pellet in pre-chilled CY lysis buffer (10 mM HEPES, pH 7.5; 0.34 M sucrose; 0.1% NP-40; 60 mM KCl; 1 mM EDTA; and 1 mM DTT), incubating it on ice for 5 min, and centrifuging it at 3,500 × g for 15 min at 4 ^0^C. The pellet was washed once with 1 mM EDTA/PBS and resuspended in pre-chilled glycerol buffer (50% glycerol; 20 mM Tris-HCl, pH 7.5; 75 mM NaCl; 0.5 mM EDTA; and 0.85 mM DTT). An equal volume of nuclei lysis buffer (10 mM HEPES, pH 7.5; 7.5 mM MgCl_2_; 0.2 mM EDTA; 0.3 M NaCl; 1 M urea; 1% NP-40; and 1 mM DTT) was added. After thorough mixing, the suspension was incubated on ice for 2-3 min and centrifuged at 16,000 × g for 2 min. The chromatin pellet was resuspended in pre-chilled eCLIP lysis buffer and subjected to sonication. The lysate was treated with RNase I to fragment RNA, after which protein-RNA complexes were immunoprecipitated using Protein G Dynabeads conjugated to anti-Flag antibody. Input samples (2% of the lysate) were retained and processed in parallel with IP samples. IP samples were stringently washed, and RNA was dephosphorylated using FastAP and T4 PNK, followed by on-bead ligation of barcoded RNA adapters to the 3′ end. RNA-protein complexes were resolved by SDS-PAGE and transferred to nitrocellulose membranes. The membrane region extending from the RBP band to 75 kDa above it was excised and treated with proteinase K. RNA was reverse transcribed using SuperScript III and subsequently treated with ExoSAP-IT to remove excess oligonucleotides. Samples were purified using Dynabeads MyOne Silane and quantified by qPCR to determine the appropriate number of PCR cycles. Libraries were amplified using Q5 PCR Master Mix and sequenced to a depth of approximately 20 million paired-end 150-bp reads on a HiSeq X Ten platform. Detailed procedures were performed as described previously.^72^

eCLIP-seq data were processed using the ENCODE standard pipeline. Briefly, raw reads were first processed with fastp (v0.23.4) to extract UMIs, followed by adapter trimming twice using Cutadapt (v4.6). Clean reads were filtered against rRNA sequences using bbduk.sh from the BBTools suite (v39.62). The remaining reads were aligned to the human reference genome (hg38) using STAR (v2.7.11a). Aligned reads were deduplicated on the basis of barcode information to remove PCR duplicates. After retaining uniquely mapped reads, Read 2 was used for peak calling with CLIPper (https://github.com/YeoLab/clippers). Consistent peaks identified in both replicates were retained for downstream analysis. Reads within each peak were quantified using featureCounts, and differential enrichment between IP and input samples was assessed using DESeq2. Peak enrichment (PE) was defined as the log_2_ ratio of IP to input reads. Peaks with *P* < 0.05 and PE ≥ 2 were considered significant.

Genome annotations and reference genome sequences were obtained from the UCSC Genome Browser. For visualization and metagene analyses, BAM files from two biological replicates were merged before sequencing-depth-normalized bigWig tracks were generated using deepTools (v3.5.3). Genes with FPKM ≥ 1 were retained for metaplot analyses. Tracks were visualized using Integrative Genomics Viewer (IGV, v2.19.7). Further analyses were performed in R using Bioconductor packages and ggplot2 for visualization. De novo motif analysis of ZC3H18-binding peaks was performed using HOMER with hg38 as the reference genome. Matched background regions were used as controls where indicated.

### RNA-seq and data analysis

All RNA-seq and poly(A) RNA-seq experiments were performed in two independent biological replicates. Stranded cDNA libraries were prepared from 1 µg total RNA isolated from ZC3H18-dTAG cells treated with DMSO or dTAG-13. Libraries were generated using the VAHTS Universal V8 RNA-seq Library Prep Kit for Illumina according to the manufacturer’s instructions, following either rRNA depletion or poly(A) selection. Stranded cDNA libraries from CBP80-dTAG cells were prepared following rRNA depletion.

Raw RNA-seq reads were trimmed for adapters and low-quality bases using Cutadapt (v4.6). The resulting reads were filtered against rRNA sequences using bbduk.sh, and reads not mapping to rRNA were aligned to the human reference genome (hg38) using STAR (v2.7.11a) with default parameters. ERCC spike-in reads were aligned to the ERCC reference sequences using STAR and quantified with featureCounts. Count matrices were normalized using the estimateSizeFactors function in DESeq2. Genes with expression levels < 1 FPKM were excluded from downstream analyses.

Published U1 AMO chromatin-associated RNA-seq data with two biological replicates per condition were processed using the same preprocessing and alignment workflow.^60^ Because no spike-in control was reported, strand-specific RPKM-normalized bigWig tracks were generated for downstream analyses. Transcription completion score (TCS) was calculated as the ratio of RPKM-normalized chromatin-associated RNA-seq signal in the terminal 15% of the gene body to that in the initial 15%, and TCS fold changes were calculated as U1 AMO/control AMO (CAMO).

Intron retention was initially assessed using IRFinder (v1.3.1). Introns with an absolute ΔIR ratio ≥ 0.1 and *P* < 0.05 were considered to show significant changes in intron retention. To distinguish bona fide splicing defects from intronic signal accumulation associated with transcriptional attenuation, we further quantified 3′ splice-site intron retention based on intron-exon junction reads. Intron-exon and exon-exon junction reads were counted using featureCounts from the Rsubread package based on the TxDb.Hsapiens.UCSC.hg38.knownGene annotation. The 3′ splice-site intron-retention rate was calculated as the fraction of intron-exon junction reads among total junction reads (intron-exon plus exon-exon junction reads). Introns showing both a significant increase in IRFinder IR ratio and a ≥ 0.1 increase in the 3′ splice-site intron-retention rate were classified as retained introns. In subsequent analyses, the 3′ splice-site intron-retention rate was used as a measure of intron retention level. For gene-feature analyses, the longest transcript isoform of each gene was selected as the representative transcript.

Splice-site strength was estimated using SpliceAI prediction scores with default parameters. For the first intron, sequences flanking the annotated splice sites were extracted in a strand-specific manner and provided to the five pretrained SpliceAI models. Donor and acceptor probabilities were averaged across the five models, and the predicted probabilities at the annotated 5′ and 3′ splice-site positions were used as splice-site scores.

### CRIC-seq and data analysis

CRIC-seq was performed in three biological replicates. For each replicate, 1 × 10^7^ DMSO- or dTAG-treated ZC3H18-dTAG cells were crosslinked with 1% formaldehyde at room temperature for 10 min and permeabilized on ice for 15 min in permeabilization buffer (10 mM Tris-HCl, pH 7.5; 10 mM NaCl; 0.5% NP-40; 0.3% Triton X-100; 0.1% Tween 20; 1× protease inhibitors; and 2 U/mL RNase inhibitor). RNA in permeabilized cells was randomly fragmented with MNase (1:10,000 dilution) at 37 ^0^C for 10 min and treated with FastAP thermosensitive alkaline phosphatase at 37 ^0^C for 15 min to generate dephosphorylated 3′ overhangs. RNA 3′ ends were labeled with pCp-biotin at 16 ^0^C overnight. The resulting RNA was sequentially treated with FastAP thermosensitive alkaline phosphatase at 37 ^0^C for 15 min and T4 PNK at 37 ^0^C for 45 min. After proximity ligation, cells were sonicated and incubated with U1A- or IgG antibody-coupled beads. Following immunoprecipitation, RNA was extracted and treated with DNase I, fragmented, enriched for C-biotin-labeled RNA, and converted into strand-specific libraries. Detailed procedures were performed as described previously.^70,73,74^ IgG IP (+pCp) and U1A IP (−pCp) libraries were sequenced in parallel to define nonspecific background. Libraries were sequenced on an Illumina NovaSeq 6000 platform (Nanjing Jiangbei New Area Biopharmaceutical Public Service Platform, Nanjing, China).

CRIC-seq data were processed as described previously.^75^ Raw reads from all CRIC-seq libraries were trimmed using Cutadapt (v4.6), and reads ≥ 40 nt were aligned to rRNA using Bowtie2 (v2.5.4). Unmapped reads were retained and duplicates were removed. As described previously,^76^ chimeric reads were extracted from STAR (v2.7.11a) and BWA (v0.7.17) aligned reads. Nonspecific background signals detected in IgG IP (+pCp) and U1A IP (-pCp) samples were excluded, and high-confidence chimeric reads with one end mapping to U1 snRNA were retained for downstream analysis. U1-5′ss chimeric reads were defined as reads with one end uniquely mapped to U1 snRNA and the other end mapped to an exon-intron (EI) region. Only regions supported by at least two high-confidence chimeric reads were retained for comparative analysis. Relative U1 recruitment efficiency was calculated by normalizing high-confidence U1-EI chimeric reads to total RNA-seq data generated under the same experimental conditions, following the established CRIC-seq normalization strategy.^70^ Genes showing at least a 1.5-fold decrease in U1-first-EI interactions upon ZC3H18 depletion were defined as U1-binding-reduced genes. Randomly selected unchanged genes were used as controls.

### TT-seq and data analysis

All TT-seq experiments were performed in two independent biological replicates. Exponentially growing CBP80-, ZC3H18-, or PHAX-dTAG HeLa cells cultured in 10-cm dishes were treated with 200 nM dTAG-13 for 12 or 6 h, as indicated, and subsequently labeled with 500 µM 4-thiouridine (4sU; Selleck) for 15 min. Cells were lysed in 5 mL TRIzol (Invitrogen), and total RNA was extracted according to the manufacturer’s instructions. The isolated RNA was spiked with 5% 4sU-labeled S2 cell total RNA. A total of 100 µg mixed RNA was fragmented with 0.2 M NaOH for 14 min and neutralized with Tris-HCl (pH 6.8; final concentration, 0.5 M), followed by ethanol precipitation. Fragmented RNA was biotinylated in 300 µL biotinylation mixture (10 mM HEPES-KOH, pH 7.5; 1 mM EDTA; and 0.167 mg/mL MTSEA-biotin) for 1 h at room temperature and purified by chloroform extraction. Denatured biotinylated RNA was captured with streptavidin magnetic beads (Invitrogen), eluted with 100 mM DTT, and purified using RNA clean beads (Vazyme). Sequencing libraries were generated using the VAHTS Universal V8 RNA-seq Library Prep Kit for Illumina (Vazyme) and sequenced on an Illumina NovaSeq 6000 platform (GENEWIZ, Suzhou, China).

TT-seq reads were trimmed as described for RNA-seq and aligned to the combined human (hg38) and Drosophila (dm6) reference genomes using STAR (v2.7.11a). Drosophila reads were used as spike-in controls to calculate sample-specific normalization factors. Low-quality alignments and PCR duplicates were removed using samtools (v1.17) and Picard (v2.23.3), respectively. Duplicate-removed BAM files from biological replicates were merged before generation of spike-in-normalized bigWig tracks for visualization and metagene analyses. Gene expression was quantified using featureCounts. DESeq2 size factors were replaced with spike-in-derived normalization factors. Strand-specific metagene profiles were generated from spike-in-normalized bigWig tracks using deepTools (v3.5.3) and further visualized in R.

POINT-seq data following 4 h of ZC3H4 degradation in HCT116 cells were processed using the same preprocessing and alignment pipeline.^60^ Each dataset included three biological replicates per condition. For metagene analyses, duplicate-removed BAM files from biological replicates were merged by condition before generating normalized bigWig tracks. For the ZC3H4-DHFR POINT-seq dataset, for which no spike-in control was reported, RPKM-normalized bigWig tracks were generated.

Genes with expression levels ≥ 1 FPKM were retained for downstream analysis. For genes with multiple TSSs, the longest gene unit was used. To assess transcription elongation defects, transcription completion score (TCS) was calculated for each gene as the ratio of TT-seq signal in the terminal 15% of the gene body to that in the initial 15%. The same TCS calculation was applied to the CBP80-dTAG, ZC3H18-dTAG TT-seq datasets, and TCS fold changes were calculated relative to the corresponding DMSO controls. Genes showing a TCS fold change < 0.7 in dTAG-treated relative to DMSO control cells, with *P* < 0.05 by empirical Bayes moderated t-test, were classified as putative transcription elongation-defective (TED) genes. Genes with a TCS fold change ≥ 1 were used as the non-TED comparison group. For putative TED and non-TED genes, first-intron splice-site strengths were quantified using SpliceAI as described above.

To further assess elongation defects within the first intron, the ratio of TT-seq signal in the last 15% to that in the first 15% of the first intron was calculated. Among putative TED genes, those showing a fold change < 0.85 in this ratio were classified as having putative first-intron elongation defects.

### QuantSeq library construction and data analysis

QuantSeq libraries were prepared from CBP80- or ZC3H18-depleted cells in two independent biological replicates, as previously described.^52^ Briefly, 500 ng total RNA was spiked with 5% S2 cell total RNA and used for library preparation with the Lexogen QuantSeq 3′ mRNA-Seq V2 Library Prep Kit REV with 12 nt Unique Dual Indices, according to the manufacturer’s protocol. First-strand cDNA synthesis was initiated by oligo(dT) priming. After the RNA was denatured at 85 ^0^C for 3 min and cooled to 42 ^0^C, a master mix containing DTT and Enzyme Mix 1 was added, and the reaction was incubated at 42 ^0^C for 15 min. The RNA template was removed with RNA Removal Solution. Second-strand synthesis was carried out with Second Strand Synthesis Mix 1 (98 ^0^C, 1 min; ramp to 25 ^0^C at 0.5 ^0^C/s; 25 ^0^C, 30 min), followed by a master mix of Second Strand Synthesis Mix 2 and Enzyme Mix 2 (25 ^0^C, 15 min). cDNA was purified with magnetic beads. Libraries were amplified with PCR Mix/PCR Enzyme Mix and one unique dual index primer pair per sample. Amplified libraries were purified with magnetic beads as described above and sequenced on an Illumina NovaSeq X Plus platform (Novogene, Beijing, China).

QuantSeq REV reads were trimmed using Cutadapt (v4.6) to remove adapters, poly(T) sequences from the 5′ end of Read 1, and poly(A) sequences from the 3′ end of Read 2. Trimmed reads were aligned to a combined human and Drosophila reference genome (hg38 and dm6) using STAR (v2.7.11a) with the following parameters: --outFilterMismatchNoverReadLmax 0.05 --alignIntronMin 20 --alignIntronMax 1000000 --outSAMattributes Standard. Drosophila reads were used as spike-in controls to calculate sample-specific normalization factors. Read 1 alignments were extracted from BAM files using samtools (v1.17). Strand-specific, spike-in-normalized bigWig tracks at single-base resolution of RNA 3′ ends were generated from Read 1 5′ end positions using deepTools (v3.5.3). For plus-strand RNA signals, the following parameters were used: --filterRNAstrand reverse --Offset 1 --binSize 1; for minus-strand RNA signals: --filterRNAstrand forward --Offset 1 --binSize 1.

Polyadenylation sites (PASs) were called following the QuantSeq-based PAS-calling strategy described by Kamieniarz-Gdula et al.^77^ Briefly, Read 1 alignments were converted to single-nucleotide RNA 3′ end positions. Potential internal priming events were removed by filtering RNA 3′ ends according to the downstream genomic sequence. RNA 3′ ends followed by six or more consecutive adenines or more than six adenines within a 10-nt window were removed, whereas those overlapping known PAS regions in PolyA_DB were retained.^78^ Filtered RNA 3′ ends from all samples were pooled in a strand-specific manner. Active PASs were identified by scanning the pooled RNA 3′ end signal using 30-nt windows. Windows containing > 30 pooled read-end counts were retained, and overlapping windows were merged. Each merged region was re-centered on the position with the highest local RNA 3′ end signal to define a 30-nt PAS region. This procedure was iterated until no overlapping PAS regions remained. Read counts for each active PAS were quantified in individual samples using the filtered RNA 3′ end positions. PASs were further annotated as intronic or 3′UTR PASs by strand-specific intersection with gene annotations.

To assess changes in intronic polyadenylation (IPA) usage, genes containing at least one active intronic PAS and one active 3′UTR PAS were analyzed for differential PAS usage. For each gene, read counts from all active intronic and 3′UTR PASs were included in the analysis. Differential PAS usage between dTAG-treated and DMSO control cells was assessed using DEXSeq across two biological replicates. Relative PAS usage was calculated as the fraction of reads assigned to each PAS among all PAS reads from the same gene to quantify the magnitude of PAS-usage changes.

Increased IPA events were defined as intronic PASs showing an increase in relative PAS usage of ≥ 0.1 in dTAG-treated cells relative to DMSO control cells with a DEXSeq *P* value < 0.05. For the first-intron IPA analyses reported in this study, only significant increased IPA events located within the first intron were considered.

### PRO-seq and data analysis

PRO-seq was performed in two biological replicates. For each replicate, ZC3H18-dTAG cells cultured in 15-cm dishes were treated with 200 nM dTAG-13 for 6 h and washed twice with 5 mL ice-cold 1× PBS. Cells were collected by scraping in 5 mL permeabilization buffer (10 mM Tris-HCl, pH 8.0; 5% glycerol; 250 mM sucrose; 10 mM KCl; 5 mM MgCl_2_; 1 mM EGTA; 0.5 mM DTT; 0.1% Igepal; 0.05% Tween-20; and 4 U/mL RNase inhibitor [SUPERase In]) and incubated on ice for 5 min. Cells were then centrifuged and washed twice with ice-cold wash buffer (10 mM Tris-HCl, pH 8.0; 10 mM KCl; 5% glycerol; 5 mM MgCl_2_; 250 mM sucrose; 1 mM EGTA; 0.5 mM DTT; and 4 U/mL RNase inhibitor). Washed nuclei were resuspended in freezing buffer (50 mM Tris-HCl, pH 8.0; 40% glycerol; 5 mM MgCl_2_; 1 mM EDTA; 0.5 mM DTT; and 4 U/mL RNase inhibitor) at a density of 3 × 10^6^ cells per 60 µL. Run-on reactions were performed by mixing 60 µL nuclear suspension, containing 3 × 10^5^ permeabilized S2 cells as spike-in, with 60 µL 2× run-on master mix (10 mM Tris-HCl, pH 8.0; 300 mM KCl; 1% Sarkosyl; 5 mM MgCl₂; 1 mM DTT; 40 µM Biotin-11-C/UTP; 40 µM A/GTP; and 0.8 U/mL RNase inhibitor) and incubating at 37 ^0^C for 5 min. Nascent RNA was extracted using TRIzol LS reagent (Invitrogen), fragmented in 0.25 M NaOH on ice for 10 min, and neutralized with Tris-HCl, pH 6.8 (final concentration, 0.5 M). Fragmented RNA was passed through a calibrated RNase-free P-30 column (Bio-Rad). After ligation of the 3′ RNA adapter using T4 RNA Ligase I (NEB), RNA was incubated with streptavidin magnetic beads (Invitrogen) in binding buffer (10 mM Tris-HCl, pH 7.4; 300 mM NaCl; 0.1% Triton X-100; and 1 mM EDTA) for 20 min at 25 ^0^C. Beads were washed once with high-salt wash buffer (50 mM Tris-HCl, pH 7.4; 2 M NaCl; 0.5% Triton X-100; and 1 mM EDTA) and once with low-salt wash buffer (5 mM Tris-HCl, pH 7.4; 0.1% Triton X-100; and 1 mM EDTA). On-bead RNA 5′-hydroxyl repair was performed in PNK mix (1× PNK buffer, 1 mM ATP, and 10 U PNK) at 37 ^0^C for 30 min. RNA 5′ decapping was then performed with RppH mix (1× ThermoPol buffer and 5 U RppH [NEB]) at 37 ^0^C for 1 h. The 5′ RNA adapter was ligated on beads using ligation mix (1× T4 RNA ligase buffer, 1 mM ATP, 15% PEG8000, and 10 U T4 RNA ligase) at 25 ^0^C for 1 h. Adapter-ligated RNA was eluted with TRIzol and reverse transcribed using SuperScript III (Invitrogen). Products were PCR-amplified, purified with DNA clean beads (Vazyme), and sequenced on an Illumina NovaSeq 6000 platform (Nanjing Jiangbei New Area Biopharmaceutical Public Service Platform, Nanjing, China).

Raw PRO-seq reads were processed using fastp (v0.23.4) for adapter trimming and UMI extraction. Reads mapping to human or Drosophila rRNA reference sequences were removed using Bowtie2 (v2.5.4). The remaining reads were aligned to the combined human and Drosophila genomes (hg38 and dm6) using Bowtie2 with default parameters, and PCR duplicates were removed using UMI-tools. Reads mapped to dm6 were used to derive spike-in normalization factors. Read 1 alignments were extracted from BAM files using samtools (v1.17), and single-nucleotide-resolution bedGraph files were generated by counting the 3′ end position of each aligned read. Strand orientation was reversed during bedGraph generation to represent the nascent RNA strand. Replicate bedGraph files were combined by summing read counts at each nucleotide, and the resulting bedGraph files were converted to bigWig format for visualization.

PRO-seq reads were quantified in two defined regions: the promoter (TSS to +100 bp) and the early gene body (TSS +250 to +2,250 bp). Genes showing a ≥ 1.2-fold reduction in promoter signal, with *P* < 0.05 by empirical Bayes moderated t-test, were classified as ZC3H18-regulated initiation-defect genes upon ZC3H18 depletion. The pausing index (PI) was calculated as the ratio of read density in the promoter to that in the early gene body. Genes showing a ≥ 1.2-fold increase in PI, with *P* < 0.05 by empirical Bayes moderated t-test, were classified as ZC3H18-regulated pause-release-defect genes upon ZC3H18 depletion.

The elongation index was calculated as previously described.^29^ Briefly, TT-seq signal was used as a measure of nascent RNA synthesis, and PRO-seq 3′ end read density was used as a measure of engaged RNAPII occupancy. The elongation index was calculated as the ratio of TT-seq to PRO-seq signal. TED genes with a first-intron elongation-index fold change ≤ 1/1.2 were classified as having slowed elongation within the first intron. These genes were further classified as first-intron reduced if PRO-seq signal decreased by ≥ 1.2-fold within the first intron, downstream reduced if PRO-seq signal decreased by ≥ 1.2-fold downstream but not within the first intron, or unchanged if neither region met the cutoff.

### Comparative analysis of first intron length across species

Genome annotations were retrieved from the NCBI RefSeq database in GTF format and imported into R using the rtracklayer package. TxDb objects were generated from selected transcripts using the makeTxDbFromGRanges function in GenomicFeatures. Intronic regions were extracted for each transcript using intronsByTranscript, and first-intron lengths were calculated from the resulting genomic coordinates for downstream analysis.

### Phylogenetic analyses

To identify potential orthologs of human CBC effector proteins (ZC3H4, ZFC3H1, PHAX, FLASH, and ZC3H18) in other species, reciprocal BLAST analyses were performed. Human effector protein sequences were first used as queries in BLASTp searches against the protein database of each target organism. Sequences with BLASTp E values < 1 × 10^-10^ were retained as candidates for reciprocal BLASTp analysis against the human proteome. Candidates that returned significant hits meeting the same E-value threshold (< 1 × 10^-10^) were considered potential orthologs for downstream analysis. Among these candidates, proteins containing the ARS2 recruitment motif [D/E]-[D/E]-G-E-I were designated as orthologs of CBC effector proteins. Protein sequences were obtained from UniProt, and divergence times were derived from previously published estimates.^79^

### Statistics and reproducibility

TT-seq, PRO-seq, QuantSeq, eCLIP-seq, and RNA-seq experiments were each performed with two independent biological replicates. U1A CRIC-seq was performed with three independent biological replicates. Immunofluorescence experiments were performed in three independent biological replicates; image quantification was carried out as described above.

Statistical analyses were performed using GraphPad Prism or R, as indicated. Details of the statistical tests used for individual experiments are provided in the corresponding figure legends. Two-sided Student’s t-tests, two-way ANOVA, two-sided Wilcoxon tests, and empirical Bayes moderated t-tests were used to compare differences between groups. Pearson correlation was used to assess agreement between biological sequencing replicates. Spearman correlation was used to compare transcriptional defects (TT-seq) between CBP80- and ZC3H18-degraded cells, as well as first-intron splicing defects (RNA-seq) between CBP80- and ZC3H18-degraded cells. Data with error bars are presented as mean ± SD. For boxplots, the center line denotes the median, the box limits indicate the first (Q1) and third (Q3) quartiles, and the whiskers extend to the most extreme values within 1.5 times the interquartile range (IQR).

## Materials availability

Materials generated in this study are available upon request from Hong Cheng.

## Data availability

The raw sequencing data generated in this study have been deposited in the Genome Sequence Archive (GSA) at the National Genomics Data Center (NGDC) and will be made publicly available upon publication in a peer-reviewed journal. This paper does not report any original code. Any additional information required to reanalyze the data reported in this paper is available from the lead contact upon request.

## Acknowledgements

We thank Dr. Douglas Black for his suggestions on the U1 rescue assay. We are also grateful to Dr. Weiping Liao for the generous gift of the pcDNA3.1-U1 snRNA plasmids. We appreciate members of the Cheng lab for helpful discussions. The work is supported by the National Key R&D Program of China [2022YFA1303300], the Strategic Priority Research Program of the Chinese Academy of Science [XDB0570100], the National Natural Science Foundation of China [32230022, 32430023], and the Open Research Fund of Beijing Advanced Center of RNA Biology (BEACON) at Peking University.

## Author information

These authors contributed equally: Hao Yun, Suying Wang, Kang Wang, Lin Xu

## Authors and Affiliations

**Key Laboratory of RNA Innovation, Science and Engineering, Shanghai Key Laboratory of Molecular Andrology, Shanghai Institute of Biochemistry and Cell Biology, Center for Excellence in Molecular Cell Science, Chinese Academy of Sciences, University of Chinese Academy of Sciences, Shanghai, China**

Hao Yun, Suying Wang, Yanan Chang, Peixuan Jia & Hong Cheng

**Zhejiang Key Laboratory of Signaling Mechanisms in Tumor Progression and Intervention, School of Life Science, Hangzhou Institute for Advanced Study, Hangzhou, University of Chinese Academy of Sciences, China**

Kang Wang, Lin Xu, Haichao Zhou & Hong Cheng

**Department of Medical Oncology, The First Hospital of China Medical University, Shenyang, China**

Xiujuan Qu

## Contributions

Conceptualization, H.C., L.X., and X.Q.; investigation, H.Y., K.W., L.X., H.Z., and Y.C.; data analysis, S.W. and P.J.; writing – original draft, H.C. and H.Y.; writing – review & editing, H.C. and L.X.; supervision, H.C., L.X., and X.Q.; funding acquisition, H.C.

---

**Extended Data Fig. 1:**
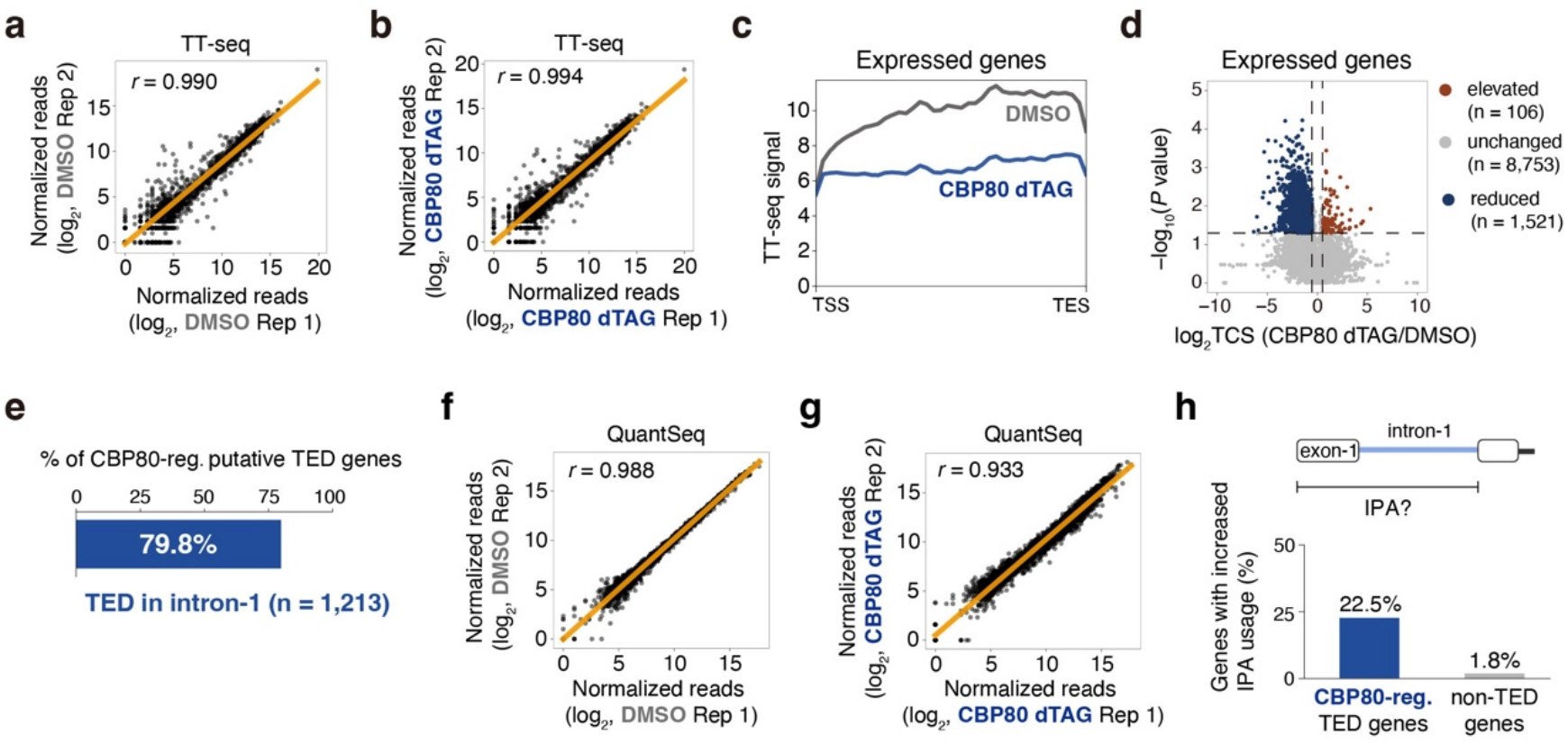
CBP80 depletion induces global transcription elongation defects. Related to Fig. 1. **a**,**b**, Scatterplots showing the correlation of TT-seq signals between two independent biological replicates of CBP80-dTAG cells treated with DMSO (a) or dTAG-13 (b) for 12 h. Pearson correlation coefficients are shown in each panel. **c**, Metagene profiles showing changes in TT-seq signal across all expressed genes (n = 10,380; FPKM ≥ 1; two biological replicates), from the TSS to the TES, upon CBP80 depletion. **d**, Scatterplot showing TT-seq–derived TCS changes across all expressed genes upon CBP80 depletion relative to DMSO treatment. Genes with TCS fold changes < 0.7 or > 1/0.7 and *P* < 0.05 by empirical Bayes moderated t-test were considered significantly changed. **e**, Bar plot showing the percentage of putative TED genes with lower TT-seq signal at the 3′ end than at the 5′ end of the first intron upon CBP80 degradation. **f**,**g**, Replicate correlation of QuantSeq signals between two biological replicates of CBP80-dTAG cells treated with DMSO (f) or dTAG-13 (g) for 12 h. Pearson correlation coefficients are shown in each panel. **h**, Top, schematic of the region used to measure IPA usage (TSS to the 3′ss of the first intron). Bottom, bar plot showing the percentage of CBP80-regulated TED genes (n = 342/1,521) and non-TED genes (n = 57/3,177) with increased IPA usage after CBP80 degradation, based on QuantSeq data (n = 2 independent biological replicates).

**Extended Data Fig. 2:**
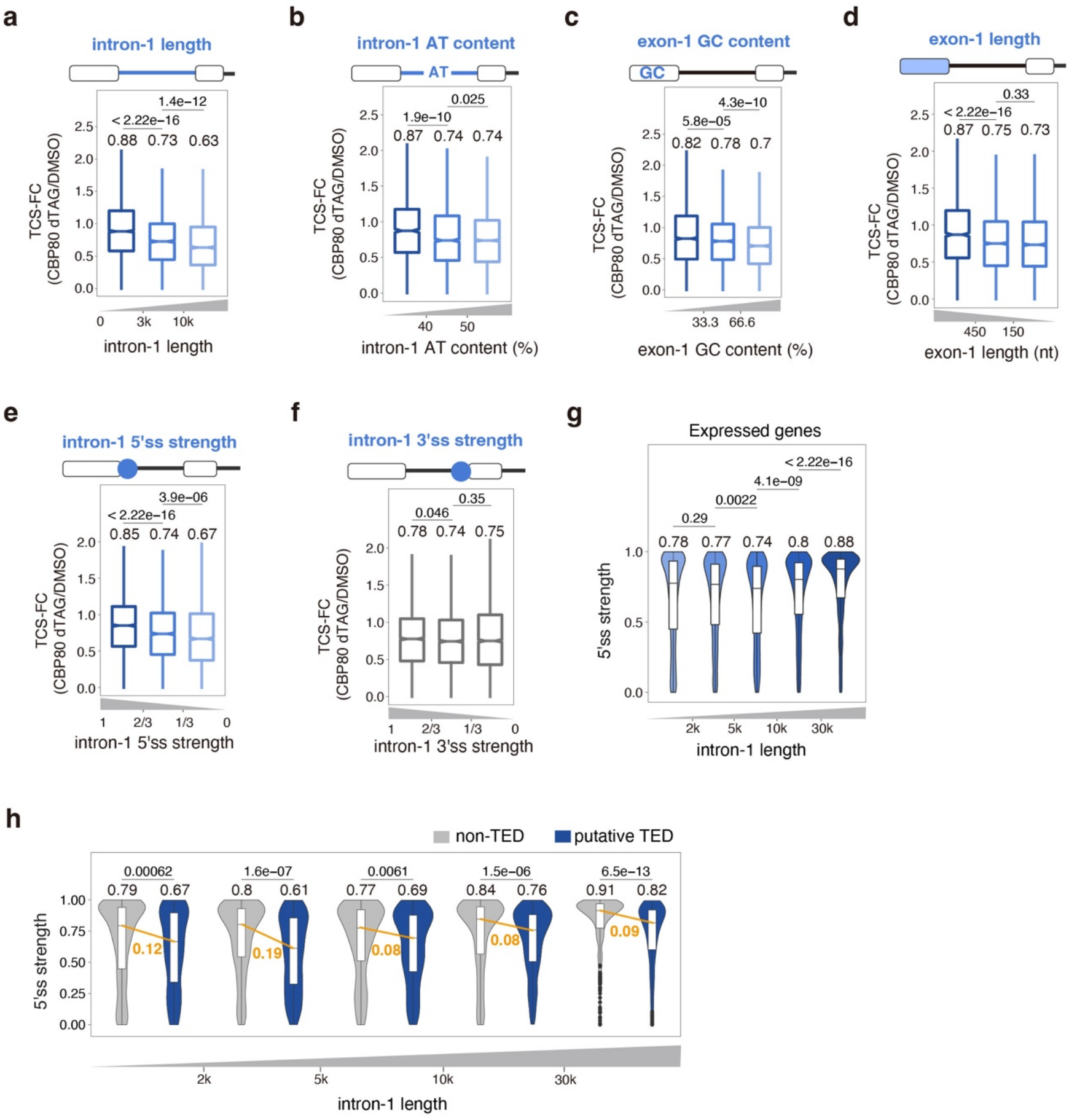
Genes with long first introns and weak 5′ss show stronger TT-seq signal reductions after CBP80 degradation. Related to Fig. 1. **a**–**f**, Boxplots showing the relationship between TCS changes upon CBP80 depletion and intron-1 length (a), intron-1 AT content (b), exon-1 GC content (c), exon-1 length (d), intron-1 5′ss strength (e), and intron-1 3′ss strength (f) across all expressed genes (n = 10,380, FPKM ≥ 1; two biological replicates). Two-tailed Wilcoxon rank-sum test for a–f. **g**, Violin plot comparing 5′ss strength across five groups stratified by intron-1 length in all expressed genes (n = 10,380; FPKM ≥ 1). Two-tailed Wilcoxon rank-sum test. **h**, Violin plot depicting 5′ss strength differences in CBP80-regulated putative TED genes and non-TED genes stratified into five groups based on first intron length. The mean differences between TED and non-TED genes in each group are labeled. The number of genes in each group is as follows: for TED genes: 0–2 kb (n = 187), 2–5 kb (n = 185), 5–10 kb (n = 230), 10–30 kb (n = 523), > 30 kb (n = 389). For non-TED genes: 0–2 kb (n = 1,298), 2–5 kb (n = 574), 5–10 kb (n = 332), 10–30 kb (n = 407), > 30 kb (n = 345). Two-tailed Wilcoxon rank-sum test.

**Extended Data Fig. 3:**
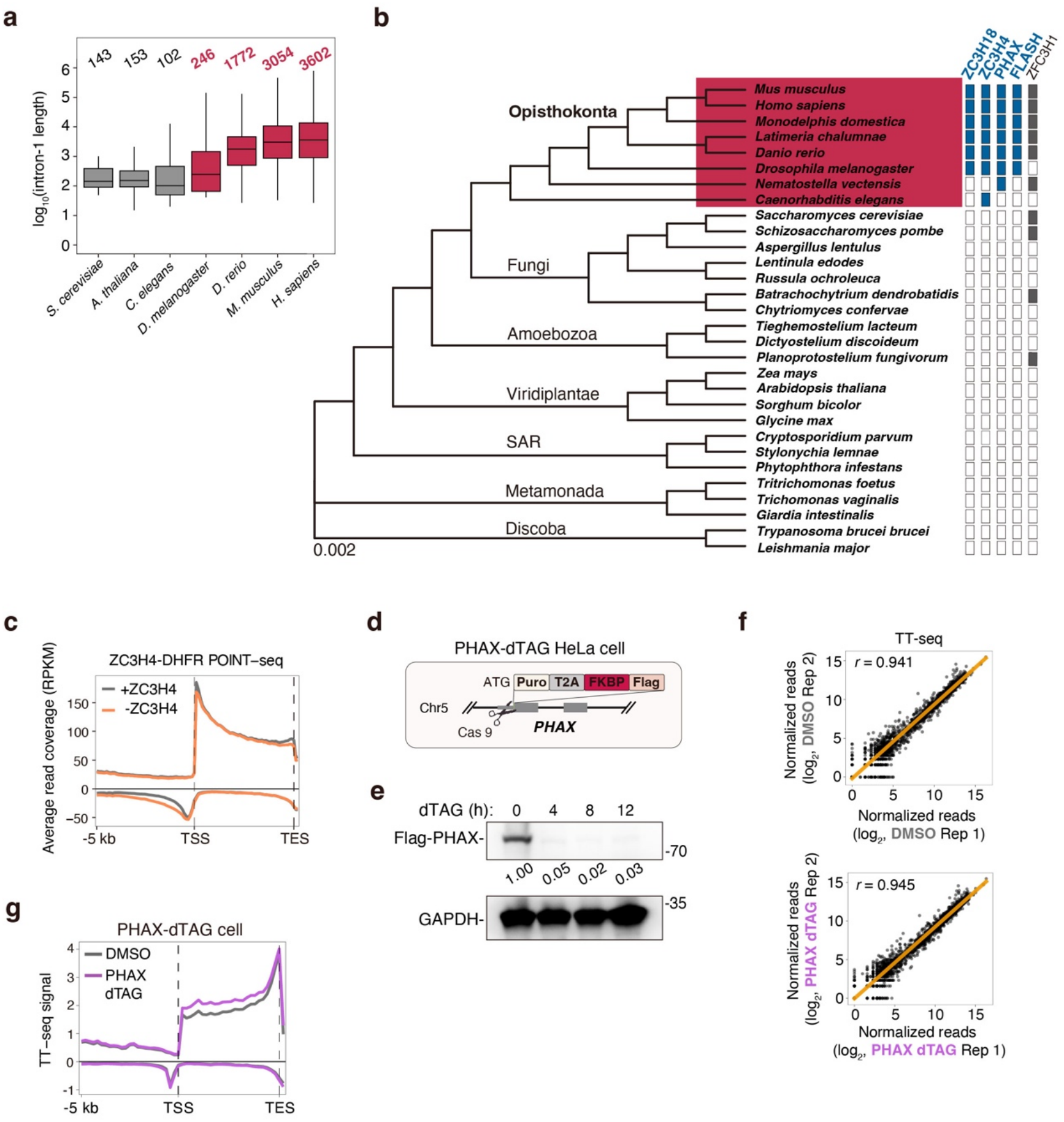
Evolutionary and functional analysis of CBC partners. Related to Fig. 2. **a**, Boxplots showing the log_10_(first intron length) of indicated species. **b**, Left, schematic depicting the relationships between the 30 species. Divergence times were taken from Steenkamp et al.^79^ Right, colored blocks denote the presence (blue or gray) of the human orthologues of CBC effectors in each species as inferred from reciprocal Blast searches. **c**, Metagene profile of published POINT-seq signals on scaled protein-coding genes under conditions with or without ZC3H4 (n = 3 independent biological replicates).^60^ Signals of sense and antisense transcripts are displayed above and below the x-axis, respectively. **d**, Strategy for construction of PHAX-dTAG cell line using CRISPR-Cas9-mediated genome editing. **e**, Western blotting to examine the PHAX protein level in PHAX-dTAG cells treated with dTAG-13 for the indicated times. Quantified PHAX signals were normalized to GAPDH and are shown relative to the 0-h time point below each lane. A representative blot is shown; n = 3 independent biological replicates. **f**, Scatterplots showing the correlation of TT-seq signals between two independent biological replicates of PHAX-dTAG cells treated with DMSO or dTAG-13 for 6 h. Pearson correlation coefficients are shown in each panel. **g**, Metagene profiles of spike-in-normalized TT-seq signals across scaled protein-coding genes in PHAX-dTAG cells treated with DMSO or dTAG-13 for 6 h (n = 2 independent biological replicates). Sense and antisense signals are above and below the x axis, respectively.

**Extended Data Fig. 4:**
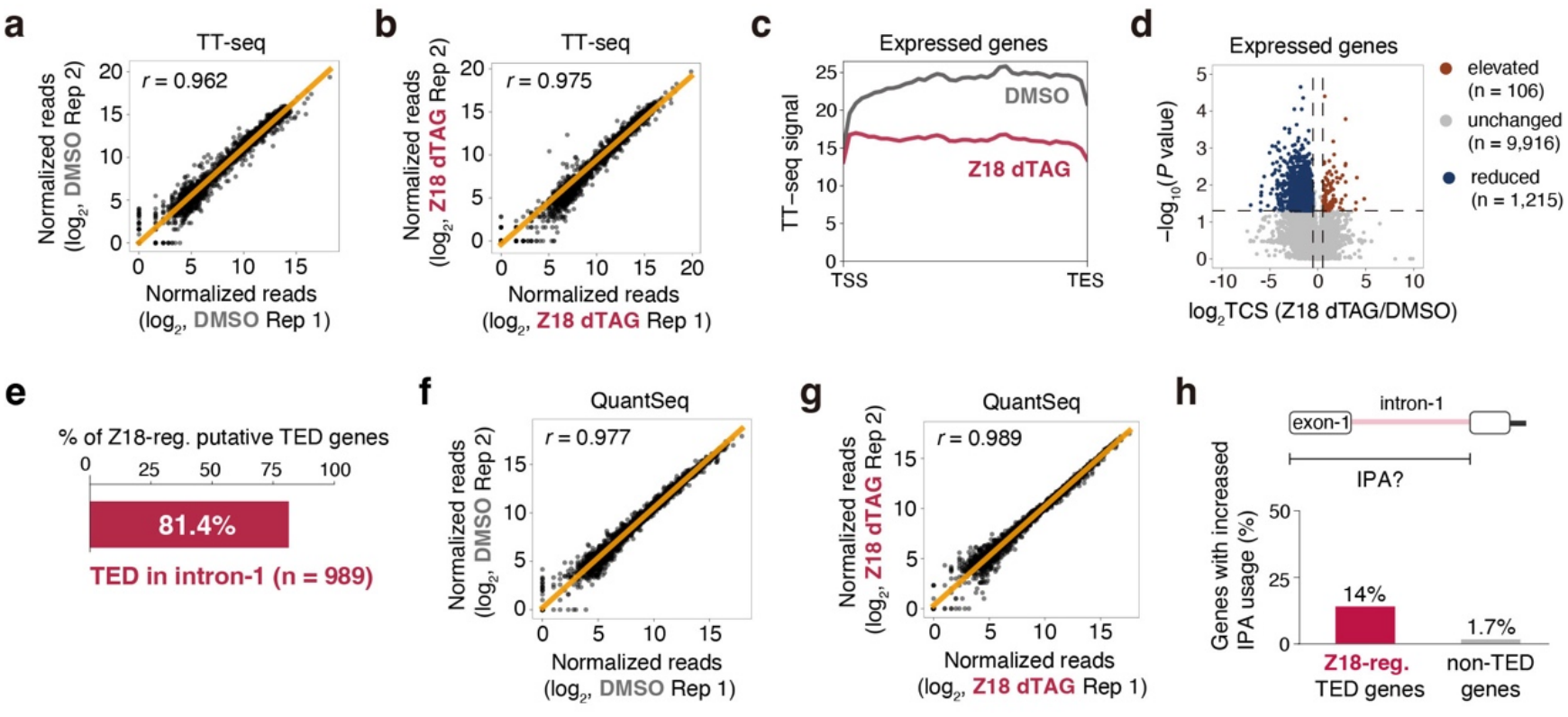
ZC3H18 degradation impairs first-intron transcription elongation similarly to CBP80 degradation. Related to Fig. 2. **a**,**b**, Scatterplots showing the correlation of TT-seq signals between two independent biological replicates of ZC3H18-dTAG cells treated with DMSO (a) or dTAG-13 (b) for 6 h. Pearson correlation coefficients are shown in each panel. **c**, Metagene profiles showing changes in TT-seq signal across all expressed genes (n = 11,237; FPKM ≥ 1; two biological replicates), from the TSS to the TES, upon ZC3H18 depletion. **d**, Scatterplot showing TT-seq–derived TCS changes across all expressed genes upon ZC3H18 depletion relative to DMSO treatment. Genes with TCS fold changes < 0.7 or > 1/0.7 and *P* < 0.05 by empirical Bayes moderated t-test were considered significantly changed. **e**, Bar plot showing the percentage of putative TED genes with lower TT-seq signal at the 3′ end than at the 5′ end of the first intron upon ZC3H18 degradation. **f**,**g**, Replicate correlation of QuantSeq signals between two biological replicates of ZC3H18-dTAG cells treated with DMSO (f) or dTAG-13 (g) for 6 h. Pearson correlation coefficients are shown in each panel. **h**, Top, schematic of the region used to measure IPA usage (TSS to the 3′ss of the first intron). Bottom, bar plot showing the percentage of ZC3H18-regulated TED genes (n = 170/1,215) and non-TED genes (n = 59/3,542) with increased IPA usage after ZC3H18 degradation, based on QuantSeq data (n = 2 independent biological replicates).

**Extended Data Fig. 5:**
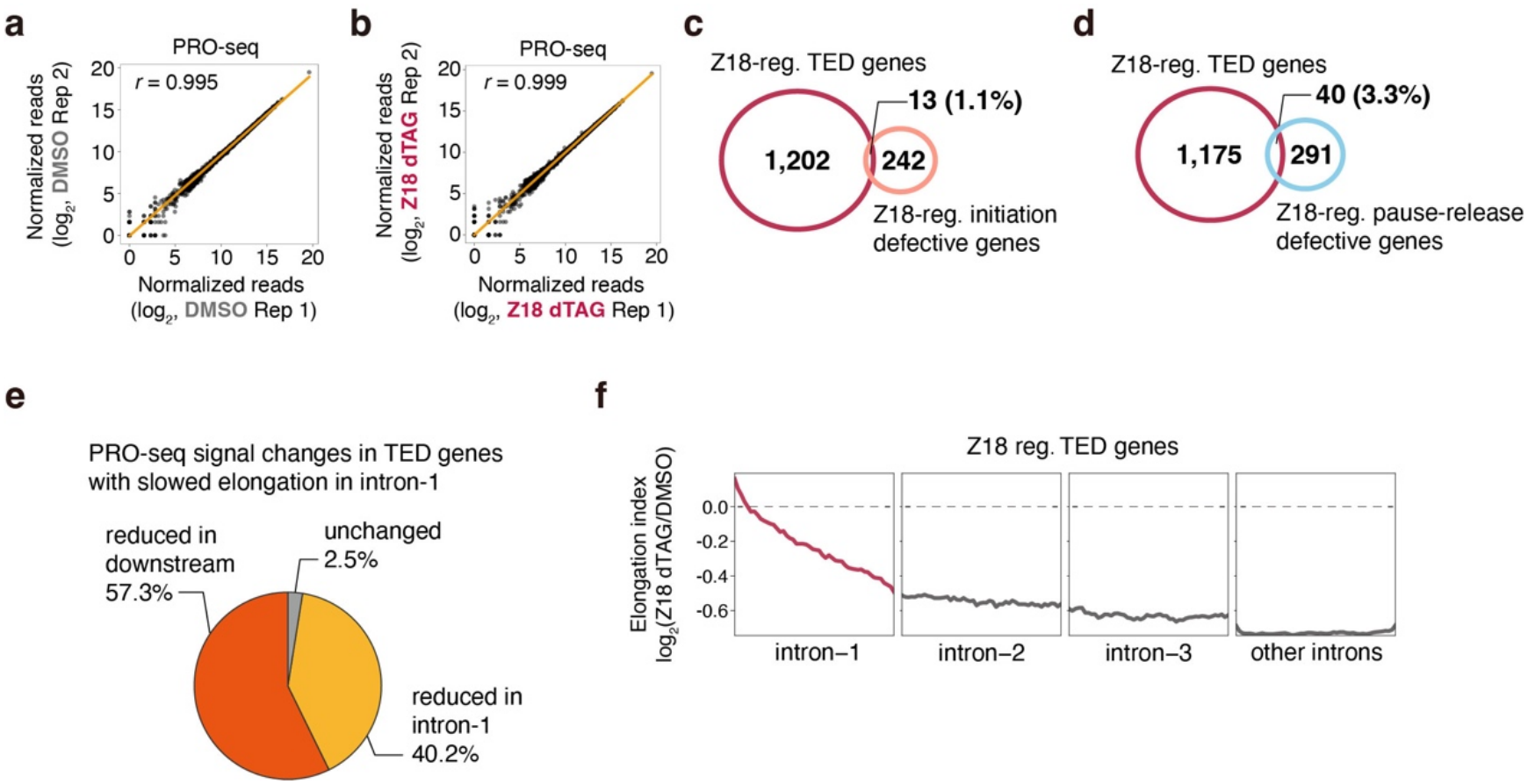
ZC3H18 degradation induces transcription elongation defects primarily within first introns. Related to Fig. 3. **a**,**b**, Scatterplots showing the correlation of PRO-seq signals between two independent biological replicates of ZC3H18-dTAG cells treated with DMSO (a) or dTAG-13 (b) for 6 h. Pearson correlation coefficients are shown in each panel. **c** and **d**, Venn diagrams showing the overlap between genes with transcription initiation (c) or promoter-proximal pause-release (d) defects, as identified by PRO-seq, and ZC3H18-regulated TED genes. **e**, Pie chart showing the distribution of genes with a reduced first-intron elongation index according to the position of reduced PRO-seq signal. **f**, Metagene profiles showing elongation-index changes across the indicated introns of TED genes following ZC3H18 degradation.

**Extended Data Fig. 6:**
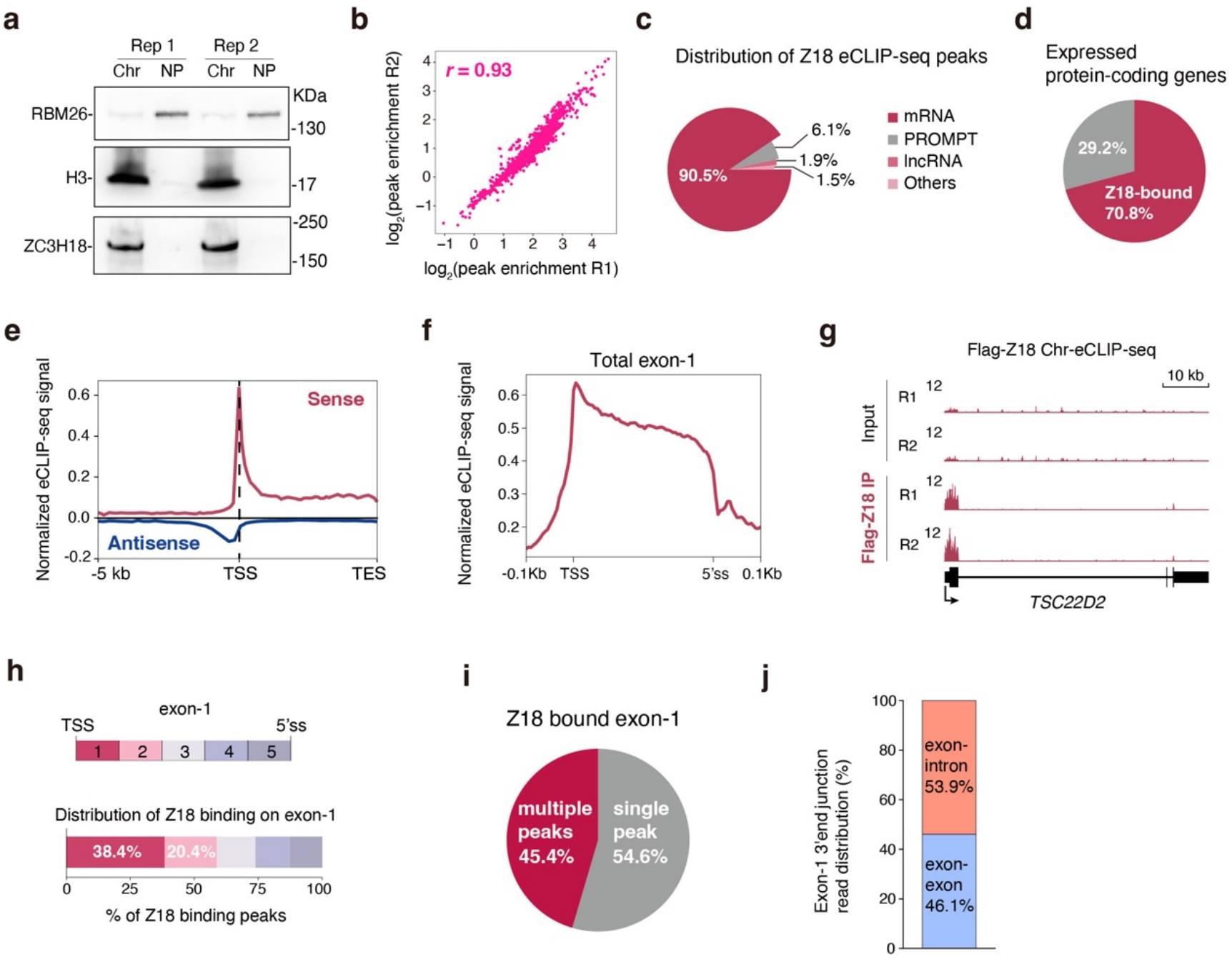
ZC3H18 is prevalently loaded onto the 5′ end of first exons in protein-coding genes. Related to Fig. 3. **a**, Western blot showing the distribution of the indicated proteins between chromatin (Chr) and nucleoplasm (NP) fractions from ZC3H18-dTAG cells. H3 and RBM26 served as markers for the Chr and NP fractions, respectively. Two independent biological replicates are shown. **b**, Correlation of ZC3H18 eCLIP-seq peak enrichment between two independent biological replicates. Pearson correlation coefficient is shown. **c**, Pie chart showing the distribution of ZC3H18-binding peak across annotated RNA regions. **d**, Pie chart showing the proportion of protein-coding genes whose transcripts were bound by ZC3H18. **e**, Scaled metagene profile showing the normalized ZC3H18 eCLIP-seq signal (log_2_ IP/Input) of protein-coding genes. Signals of sense and antisense transcripts are displayed above and below the x-axis, respectively. **f**, Metagene plot showing normalized ZC3H18 eCLIP-seq signals (log_2_ IP/Input) across the first exon. **g**, ZC3H18 eCLIP-seq tracks of a representative example (*TSC22D2*) from two biological replicates. **h**, Stacked bar plot showing the distribution of ZC3H18-binding peak summits across exon-1. **i**, Pie chart showing the proportion of genes with single or multiple ZC3H18 binding peaks in the first exon. **j**, Bar plot showing the distribution of ZC3H18 eCLIP-seq reads at the 3′ end of the first exon.

**Extended Data Fig. 7:**
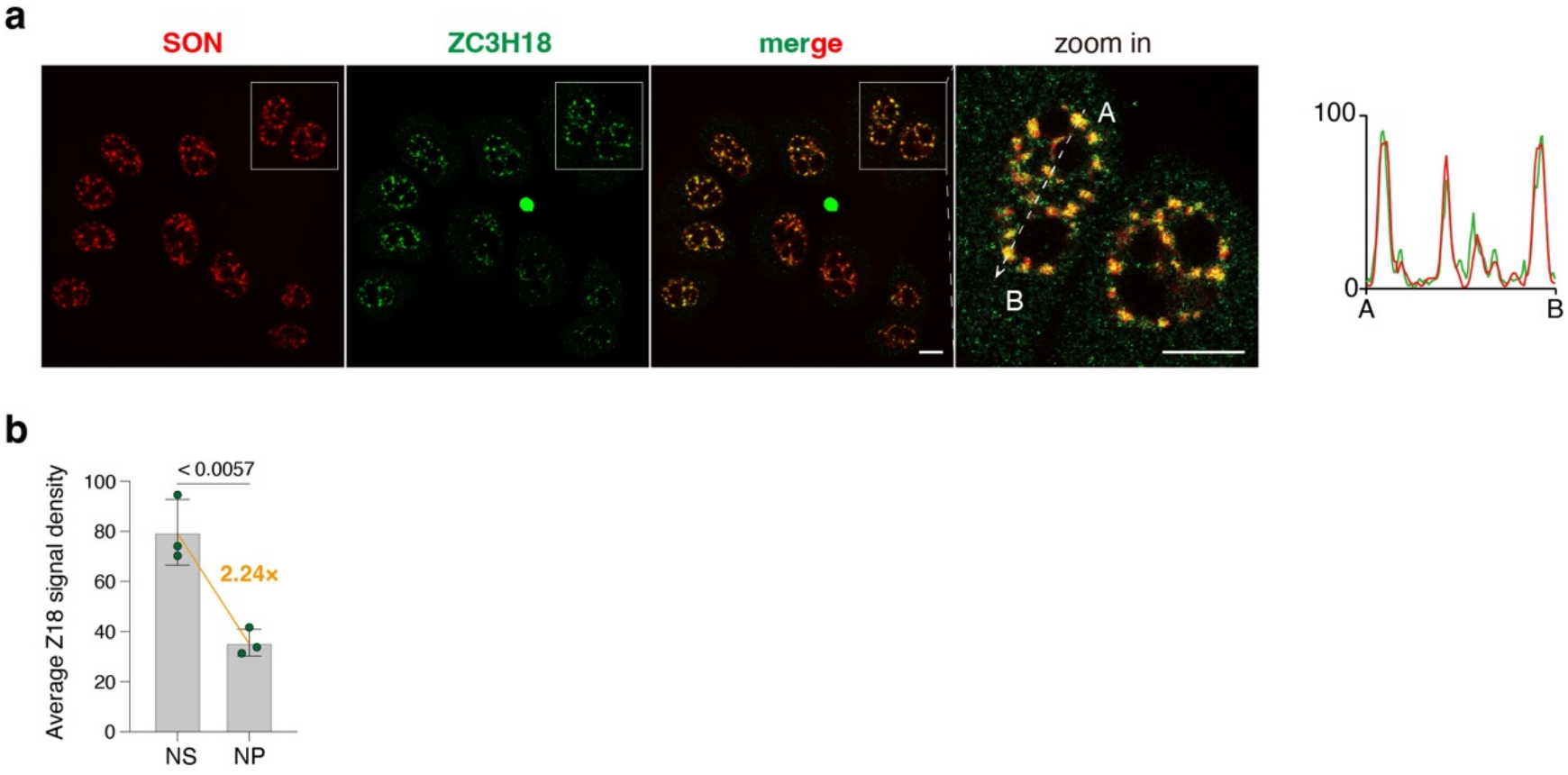
ZC3H18 interacts with numerous splicing factors and localizes to nuclear speckles. Related to Fig. 4. **a**, Left, representative confocal images showing SON (a nuclear speckle marker, red), ZC3H18 (green), merged signals, and a magnified view of the boxed region in HeLa cells (n = 3 independent biological replicates). Scale bar, 10 μm. Right, the green and red lines in the graphs show the intensities of ZC3H18 and SON IF signals along the freely positioned arrow indicated from A to B. **b**, Bar plots showing the average ZC3H18 signal density in nuclear speckles (NS) and the nucleoplasm (NP). Each dot represents the mean signal density of one independent biological replicate (40 nuclei per replicate). Bars represent the mean ± SD of the three biological replicates (n = 3). Two-tailed paired t test.

**Extended Data Fig. 8:**
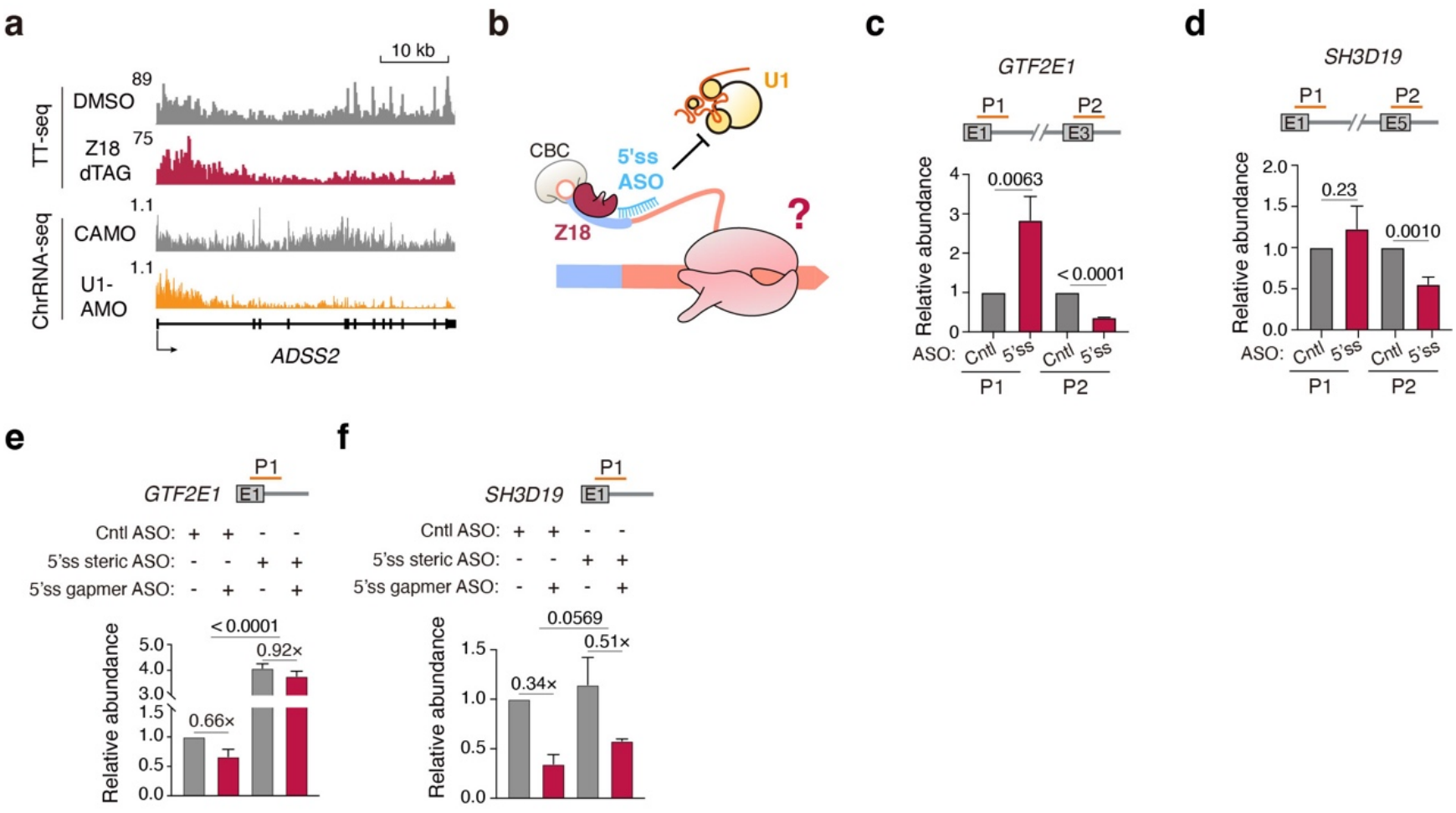
Blocking U1 binding at the first 5′ss leads to a transcription elongation defect. Related to Fig. 5. **a**, Genomic browser tracks for *ADSS2* showing TT-seq signals upon ZC3H18 degradation and ChrRNA-seq signals following U1-AMO treatment.^60^ **b**, Diagram depicting the ASO-mediated blockade of U1 snRNP recruitment at the first 5′ss. **c** and **d**, Top, schematic indicating the locations of PCR products (P1 and P2, orange). Bottom, RT-qPCR to measure the relative RNA abundance of indicated regions in *GTF2E1* (c) and *SH3D19* (d) in response to treatment with Cntl (non-targeting ASO) or first 5′ss ASO. Mean ± SD, n = 3; two-tailed t test. **e**,**f**, RT-qPCR validation of the specificity of the 5′ss steric-blocking ASOs in ZC3H18-dTAG cells 24 h after transfection with Cntl or a 5′ss-targeting gapmer ASO, with or without the corresponding 5′ss steric-blocking ASO. P1 amplifies the exon-1–intron-1 junction of *GTF2E1* (e) or *SH3D19* (f). Mean ± SD, n = 3; two-tailed t test.

**Extended Data Fig. 9:**
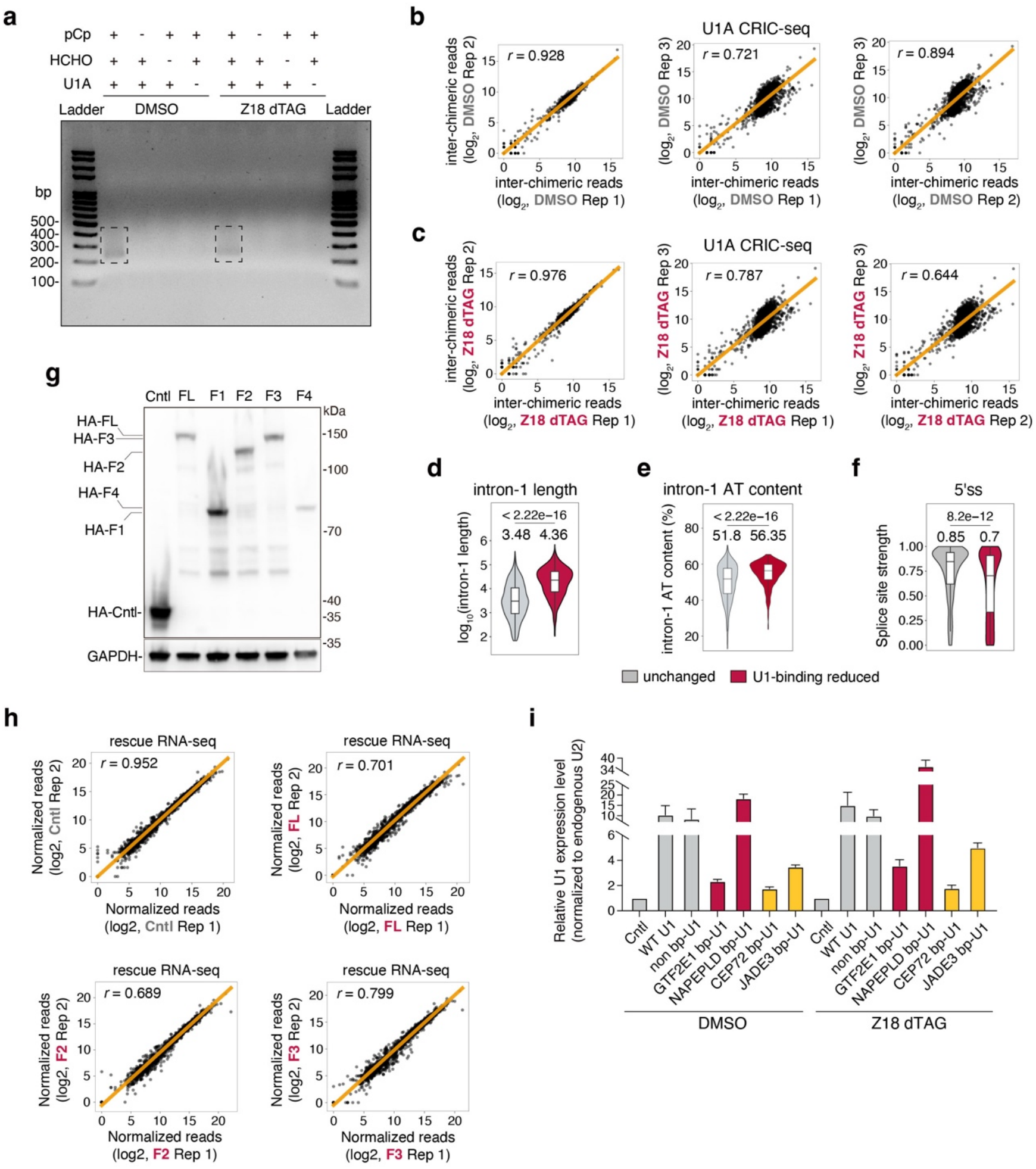
ZC3H18 facilitates U1 engagement at weak 5′ss in first introns. Related to Fig. 5. **a**, Agarose gel showing PCR products of U1A CRIC-seq libraries; a representative gel is shown (n = 3 independent biological replicates). **b**,**c**, Correlation of U1A CRIC-seq intermolecular chimeric read counts among three independent biological replicates of ZC3H18-dTAG cells treated with DMSO (b) or dTAG-13 (c) for 6 h. Pearson correlation coefficients are shown in each panel. **d**–**f**, Violin plots comparing the first-intron length (d), first-intron AT content (e), and first-intron 5′ss strength (f) between genes with reduced (n = 546) or unchanged (n = 1,000) normalized frequency of U1-exon-1–intron-1 chimeric reads after ZC3H18 degradation. Two-tailed Wilcoxon rank-sum test. **g**, Western blot showing the expression levels of Cntl, ZC3H18-FL, and the indicated ZC3H18-fragments. GAPDH was used as a loading control. A representative blot is shown; n = 3 independent biological replicates. **h**, Scatterplots showing the correlation of rescue RNA-seq signals between two independent biological replicates in ZC3H18-dTAG cells overexpressing the indicated constructs (Cntl, FL, F2 and F3) after ZC3H18 degradation. Pearson correlation coefficients are shown in each panel. **i**, Bar plot showing the relative expression levels of the indicated U1 snRNAs normalized to endogenous U2 snRNA. Mean ± SD, n = 3; two-tailed t test.

**Extended Data Fig. 10:**
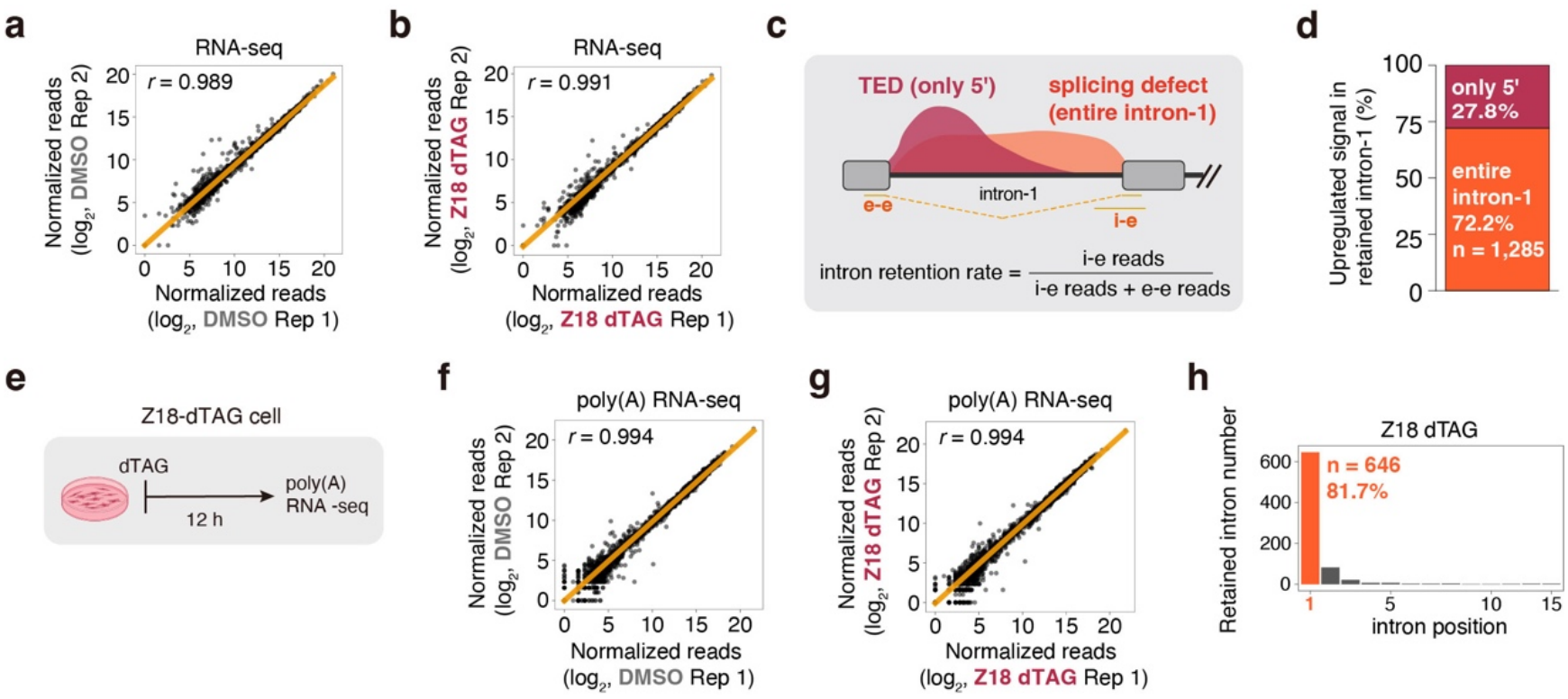
ZC3H18 degradation preferentially causes splicing defects of long first introns. Related to Fig. 6. **a**,**b**, Scatterplots showing the correlation of RNA-seq signals between two independent biological replicates of ZC3H18-dTAG cells treated with DMSO (a) or dTAG-13 (b) for 6 h. Pearson correlation coefficients are shown in each panel. **c**, Schematic diagram of the analytical approach used to define *bona fide* retained first introns from rRNA-depleted RNA-seq data. **d**, Bar plot showing the distribution of increased first-intron signals upon ZC3H18 depletion, classified as either localized exclusively at the 5′ end or distributed evenly across the entire first intron (72.2%, n = 1,285). **e**, Schematic of the experimental design for poly(A) RNA-seq in ZC3H18-dTAG cells. **f**,**g**, Scatterplots showing the correlation of poly(A) RNA-seq signals between two independent biological replicates of ZC3H18-dTAG cells treated with DMSO (f) or dTAG-13 (g) for 12 h. Pearson correlation coefficients are shown in each panel. **h**, Bar plot showing the frequency of retained introns according to their absolute positions within genes, as assessed by poly(A) RNA-seq in ZC3H18-dTAG cells following 12 h of dTAG-13 treatment.

**Extended Data Fig. 11:**
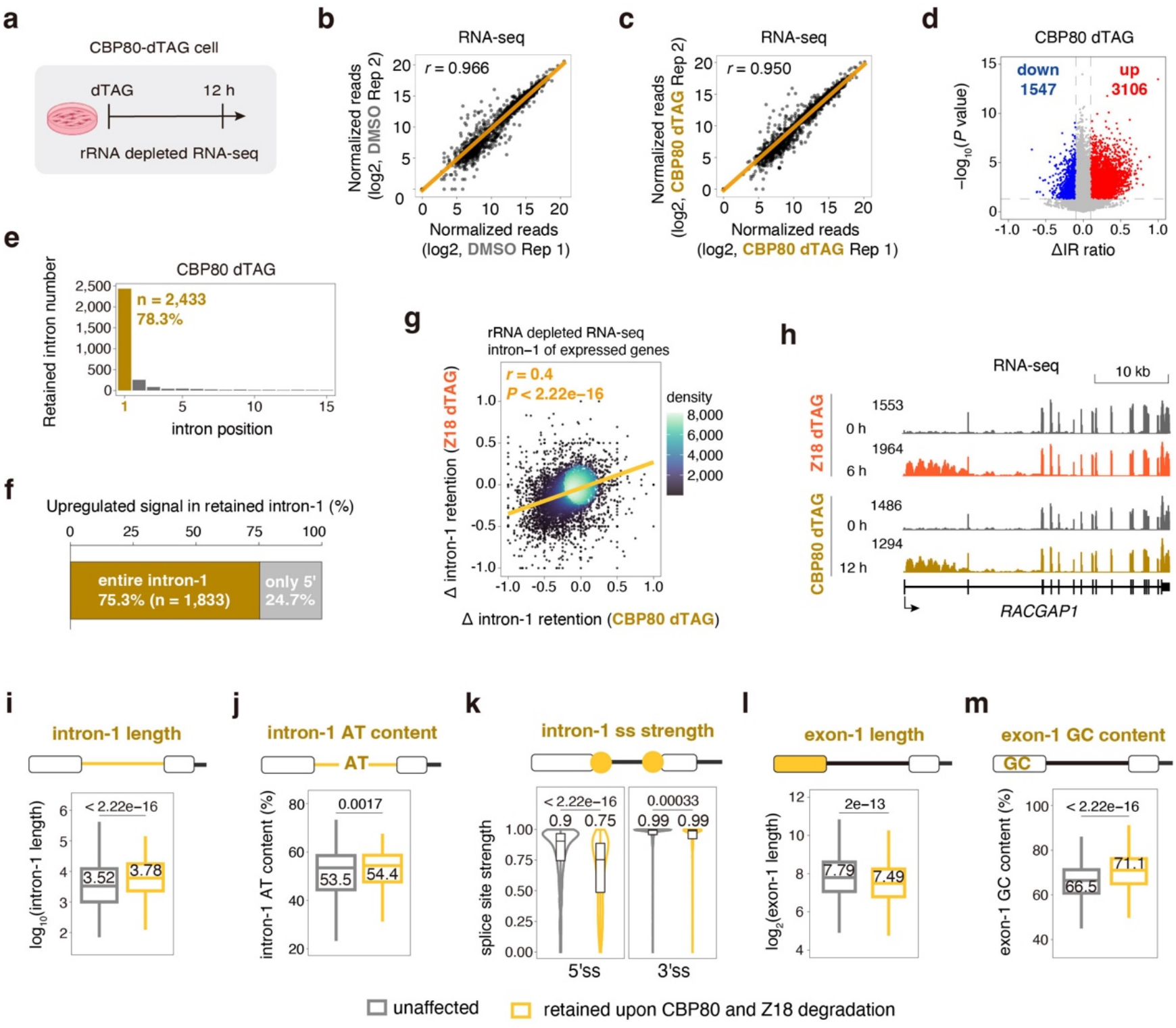
CBP80 degradation phenocopies the first-intron splicing defects induced by ZC3H18 degradation. Related to Fig. 6. **a**, Schematic of the experimental workflow for rRNA-depleted RNA-seq analysis in CBP80-dTAG cells. **b**,**c**, Scatterplots showing the correlation of RNA-seq signals between two independent biological replicates of CBP80-dTAG cells treated with DMSO (b) or dTAG-13 (c) for 12 h. Pearson correlation coefficients are shown in each panel. **d**, Volcano plot showing changes in intron retention (ΔIR) in CBP80-dTAG cells treated with dTAG-13 for 12 h relative to DMSO (n = 2 independent biological replicates). Introns with an absolute ΔIR ratio ≥ 0.1 and *P* < 0.05 were considered significantly changed. **e**, Bar plot displaying the frequency of retained introns across their absolute positions, as assessed by rRNA-depleted RNA-seq in CBP80-dTAG cells following 12 h dTAG-13 treatment. **f**, Bar plot showing the distribution of increased first-intron signals upon CBP80 depletion, classified as either localized exclusively at the 5′ end or distributed evenly across the entire first intron (75.3%, n = 1,833). **g**, Correlation of first-intron retention changes in CBP80- versus ZC3H18-depleted cells across all expressed genes. Spearman correlation coefficient and *P* value are indicated. Orange line, linear regression fit. **h**, RNA-seq signals of *RACGAP1*, showing first-intron retention in ZC3H18-dTAG cells and CBP80-dTAG cells treated with dTAG-13 for the indicated times. **i**–**m**, Boxplots and violin plots comparing the intron-1 length (i), intron-1 AT content (j), intron-1 5′ss and 3′ss strength (k), exon-1 length (l), and exon-1 GC content (m) between the genes whose first intron retention is co-regulated by ZC3H18 and CBP80 and unaffected genes. Two-tailed Wilcoxon rank-sum test for i–m.

## References

1. McCoy, M. J. & Fire, A. Z. Intron and gene size expansion during nervous system evolution. BMC Genomics 21, 360 (2020).

2. Bradnam, K. R. & Korf, I. Longer First Introns Are a General Property of Eukaryotic Gene Structure. PLoS ONE 3, e3093 (2008).

3. Dvorak, P., Hanicinec, V. & Soucek, P. The position of the longest intron is related to biological functions in some human genes. Front. Genet. 13, 1085139 (2023).

4. Li, H., Chen, D. & Zhang, J. Analysis of Intron Sequence Features Associated with Transcriptional Regulation in Human Genes. PLoS ONE 7, e46784 (2012).

5. Anastasiadi, D., Esteve-Codina, A. & Piferrer, F. Consistent inverse correlation between DNA methylation of the first intron and gene expression across tissues and species. Epigenetics Chromatin 11, 37 (2018).

6. Park, S. G., Hannenhalli, S. & Choi, S. S. Conservation in first introns is positively associated with the number of exons within genes and the presence of regulatory epigenetic signals. BMC Genomics 15, 526 (2014).

7. Gallegos, J. E. & Rose, A. B. The enduring mystery of intron-mediated enhancement. Plant Sci. 237, 8–15 (2015).

8. Nott, A., Meislin, S. H. & Moore, M. J. A quantitative analysis of intron effects on mammalian gene expression. RNA 9, 607–617 (2003).

9. Zamft, B., Bintu, L., Ishibashi, T. & Bustamante, C. Nascent RNA structure modulates the transcriptional dynamics of RNA polymerases. Proc. Natl. Acad. Sci. 109, 8948–8953 (2012).

10. Turowski, T. W. et al. Nascent Transcript Folding Plays a Major Role in Determining RNA Polymerase Elongation Rates. Mol. Cell 79, 488–503.e11 (2020).

11. Tian, B. & Graber, J. H. Signals for pre-mRNA cleavage and polyadenylation. WIREs RNA 3, 385–396 (2012).

12. Proudfoot, N. J. Transcriptional termination in mammals: Stopping the RNA polymerase II juggernaut. Science 352, aad9926 (2016).

13. De Conti, L., Baralle, M. & Buratti, E. Exon and intron definition in pre-mRNA splicing. WIREs RNA 4, 49–60 (2013).

14. Sibley, C. R. et al. Recursive splicing in long vertebrate genes. Nature 521, 371– 375 (2015).

15. Glémin, S., Clément, Y., David, J. & Ressayre, A. GC content evolution in coding regions of angiosperm genomes: a unifying hypothesis. Trends Genet. 30, 263–270 (2014).

16. Zhu, L. et al. Patterns of exon-intron architecture variation of genes in eukaryotic genomes. BMC Genomics 10, 47 (2009).

17. Sidorenkov, I., Komissarova, N. & Kashlev, M. Crucial Role of the RNA:DNA Hybrid in the Processivity of Transcription. Mol. Cell 2, 55–64 (1998).

18. Venters, C. C., Oh, J.-M., Di, C., So, B. R. & Dreyfuss, G. U1 snRNP Telescripting: Suppression of Premature Transcription Termination in Introns as a New Layer of Gene Regulation. Cold Spring Harb. Perspect. Biol. 11, a032235 (2019).

19. Vlaming, H., Mimoso, C. A., Field, A. R., Martin, B. J. E. & Adelman, K. Screening thousands of transcribed coding and non-coding regions reveals sequence determinants of RNA polymerase II elongation potential. Nat. Struct. Mol. Biol. 29, 613–620 (2022).

20. Damgaard, C. K. et al. A 5′ Splice Site Enhances the Recruitment of Basal Transcription Initiation Factors In Vivo. Mol. Cell 29, 271–278 (2008).

21. Fiszbein, A., Krick, K. S., Begg, B. E. & Burge, C. B. Exon-Mediated Activation of Transcription Starts. Cell 179, 1551–1565.e17 (2019).

22. Furger, A., Binnie, J. M. O., Alexandra Lee, B. A. & Proudfoot, N. J. Promoter proximal splice sites enhance transcription. Genes Dev. 16, 2792–2799 (2002).

23. Almada, A. E., Wu, X., Kriz, A. J., Burge, C. B. & Sharp, P. A. Promoter directionality is controlled by U1 snRNP and polyadenylation signals. Nature 499, 360–363 (2013).

24. Chiu, A. C. et al. Transcriptional Pause Sites Delineate Stable Nucleosome-Associated Premature Polyadenylation Suppressed by U1 snRNP. Mol. Cell 69, 648–663.e7 (2018).

25. Oh, J.-M. et al. U1 snRNP telescripting regulates a size–function-stratified human genome. Nat. Struct. Mol. Biol. 24, 993–999 (2017).

26. Kaida, D. et al. U1 snRNP protects pre-mRNAs from premature cleavage and polyadenylation. Nature 468, 664–668 (2010).

27. Berg, M. G. et al. U1 snRNP Determines mRNA Length and Regulates Isoform Expression. Cell 150, 53–64 (2012).

28. So, B. R. et al. A Complex of U1 snRNP with Cleavage and Polyadenylation Factors Controls Telescripting, Regulating mRNA Transcription in Human Cells. Mol. Cell 76, 590–599.e4 (2019).

29. Mimoso, C. A. & Adelman, K. U1 snRNP increases RNA Pol II elongation rate to enable synthesis of long genes. Mol. Cell 83, 1264–1279.e10 (2023).

30. Zhang, Z. et al. Structural insights into the cross-exon to cross-intron spliceosome switch. Nature 630, 1012–1019 (2024).

31. Ghosh, A. & Lima, C. D. Enzymology of RNA cap synthesis. WIREs RNA 1, 152– 172 (2010).

32. Ramanathan, A., Robb, G. B. & Chan, S.-H. mRNA capping: biological functions and applications. Nucleic Acids Res. 44, 7511–7526 (2016).

33. Ohno, M., Kataoka, N. & Shimura, Y. A nuclear cap binding protein from HeLa cells. Nucleic Acids Res. 18, 6989–6995 (1990).

34. Rozen, F. & Sonenberg, N. Identification of nuclear cap specific proteins in HeLa cells. Nucleic Acids Res. 15, 6489–6500 (1987).

35. Gonatopoulos-Pournatzis, T. & Cowling, V. H. Cap-binding complex (CBC). Biochem. J. 457, 231–242 (2014).

36. Gruber, J. J. et al. Ars2 Links the Nuclear Cap-Binding Complex to RNA Interference and Cell Proliferation. Cell 138, 328–339 (2009).

37. Lahudkar, S. et al. The mRNA cap-binding complex stimulates the formation of pre-initiation complex at the promoter via its interaction with Mot1p in vivo. Nucleic Acids Res. 39, 2188–2209 (2011).

38. Lenasi, T., Peterlin, B. M. & Barboric, M. Cap-binding Protein Complex Links Pre-mRNA Capping to Transcription Elongation and Alternative Splicing through Positive Transcription Elongation Factor b (P-TEFb). J. Biol. Chem. 286, 22758– 22768 (2011).

39. Rambout, X. & Maquat, L. E. The nuclear cap-binding complex as choreographer of gene transcription and pre-mRNA processing. Genes Dev. 34, 1113–1127 (2020).

40. Kataoka, N. The Nuclear Cap-Binding Complex, a multitasking binding partner of RNA polymerase II transcripts. J. Biochem. (Tokyo) 175, 9–15 (2024).

41. Lewis, J. D., Izaurralde, E., Jarmolowski, A., McGuigan, C. & Mattaj, I. W. A nuclear cap-binding complex facilitates association of U1 snRNP with the cap-proximal 5’ splice site. Genes Dev. 10, 1683–1698 (1996).

42. Zhang, H. et al. Cap-binding complex assists RNA polymerase II transcription in plant salt stress response. Plant Cell Environ. 45, 2780–2793 (2022).

43. Izaurralde, E. et al. A nuclear cap binding protein complex involved in pre-mRNA splicing. Cell 78, 657–668 (1994).

44. Garland, W. & Jensen, T. H. Nuclear sorting of short RNA polymerase II transcripts. Mol. Cell 84, 3644–3655 (2024).

45. Schulze, W. M., Stein, F., Rettel, M., Nanao, M. & Cusack, S. Structural analysis of human ARS2 as a platform for co-transcriptional RNA sorting. Nat. Commun. 9, 1701 (2018).

46. Dubiez, E. et al. Structural basis for competitive binding of productive and degradative co-transcriptional effectors to the nuclear cap-binding complex. Cell Rep. 43, 113639 (2024).

47. Winczura, K. et al. Characterizing ZC3H18, a Multi-domain Protein at the Interface of RNA Production and Destruction Decisions. Cell Rep. 22, 44–58 (2018).

48. Polák, P. et al. Dual agonistic and antagonistic roles of ZC3H18 provide for co-activation of distinct nuclear RNA decay pathways. Cell Rep. 42, 113325 (2023).

49. Andersen, P. R. et al. The human cap-binding complex is functionally connected to the nuclear RNA exosome. Nat. Struct. Mol. Biol. 20, 1367–1376 (2013).

50. Dubbury, S. J., Boutz, P. L. & Sharp, P. A. CDK12 regulates DNA repair genes by suppressing intronic polyadenylation. Nature 564, 141–145 (2018).

51. Krajewska, M. et al. CDK12 loss in cancer cells affects DNA damage response genes through premature cleavage and polyadenylation. Nat. Commun. 10, 1757 (2019).

52. Moll, P., Ante, M., Seitz, A. & Reda, T. QuantSeq 3′ mRNA sequencing for RNA quantification. Nat. Methods 11, i–iii (2014).

53. Rouvière, J. O. et al. ARS2 instructs early transcription termination-coupled RNA decay by recruiting ZC3H4 to nascent transcripts. Mol. Cell 83, 2240–2257.e6 (2023).

54. Foucher, A.-E. et al. Structural analysis of Red1 as a conserved scaffold of the RNA-targeting MTREC/PAXT complex. Nat. Commun. 13, 4969 (2022).

55. Kiriyama, M., Kobayashi, Y., Saito, M., Ishikawa, F. & Yonehara, S. Interaction of FLASH with Arsenite Resistance Protein 2 Is Involved in Cell Cycle Progression at S Phase. Mol. Cell. Biol. 29, 4729–4741 (2009).

56. O’Sullivan, C. et al. Mutagenesis of ARS2 Domains To Assess Possible Roles in Cell Cycle Progression and MicroRNA and Replication-Dependent Histone mRNA Biogenesis. Mol. Cell. Biol. 35, 3753–3767 (2015).

57. Barcaroli, D. et al. FLASH is required for histone transcription and S-phase progression. Proc. Natl. Acad. Sci. 103, 14808–14812 (2006).

58. Mimoso, C. A., Vlaming, H., De Wagenaar, N. P., Siegenfeld, A. P. & Adelman, K. Restrictor slows RNAPII elongation to promote termination at noncoding RNA loci. Genes Dev. 39, 868–885 (2025).

59. Estell, C., Łazowski, K., Eaton, J. D. & West, S. Sequential verification of transcription by Integrator and Restrictor. Mol. Cell S1097276525007853 (2025) doi:10.1016/j.molcel.2025.09.025.

60. Estell, C. et al. A restrictor complex of ZC3H4, WDR82, and ARS2 integrates with PNUTS to control unproductive transcription. Mol. Cell 83, 2222–2239.e5 (2023).

61. Austenaa, L. M. I. et al. A first exon termination checkpoint preferentially suppresses extragenic transcription. Nat. Struct. Mol. Biol. 28, 337–346 (2021).

62. Estell, C. & West, S. ZC3H4/Restrictor Exerts a Stranglehold on Pervasive Transcription. J. Mol. Biol. 437, 168707 (2025).

63. Veloso, A. et al. Rate of elongation by RNA polymerase II is associated with specific gene features and epigenetic modifications. Genome Res. 24, 896–905 (2014).

64. Žumer, K., et al. Two distinct mechanisms of RNA polymerase II elongation stimulation in vivo. Mol. Cell 81, 3096–3109.e8 (2021).

65. Caizzi, L. et al. Efficient RNA polymerase II pause release requires U2 snRNP function. Mol. Cell 81, 1920–1934.e9 (2021).

66. Bhat, P., Honson, D. & Guttman, M. Nuclear compartmentalization as a mechanism of quantitative control of gene expression. Nat. Rev. Mol. Cell Biol. 22, 653–670 (2021).

67. Spector, D. L. & Lamond, A. I. Nuclear Speckles. Cold Spring Harb. Perspect. Biol. 3, a000646–a000646 (2011).

68. Zhang, L. et al. Structure of a transcribing Pol II-DSIF-SPT6-U1 snRNP complex. Nat. Commun. 16, 5823 (2025).

69. Zhang, S. et al. Structure of a transcribing RNA polymerase II–U1 snRNP complex. Science 371, 305–309 (2021).

70. Ye, R. et al. Capture RIC-seq reveals positional rules of PTBP1-associated RNA loops in splicing regulation. Mol. Cell 83, 1311–1327.e7 (2023).

71. Le Hir, H., Nott, A. & Moore, M. J. How introns influence and enhance eukaryotic gene expression. Trends Biochem. Sci. 28, 215–220 (2003).

72. Van Nostrand, E. L. et al. Robust transcriptome-wide discovery of RNA-binding protein binding sites with enhanced CLIP (eCLIP). Nat. Methods 13, 508–514 (2016).

73. Fan, J. et al. Dual modes of ZFC3H1 confer selectivity in nuclear RNA sorting. Mol. Cell 84, 4297–4313.e7 (2024).

74. Ye, R., Hu, N. & Xue, Y. CRIC-seq protocol for in situ profiling of proximal RNA-RNA contacts associated with RNA-binding proteins. STAR Protoc. 4, 102401 (2023).

75. Cai, Z. et al. RIC-seq for global in situ profiling of RNA–RNA spatial interactions. Nature 582, 432–437 (2020).

76. Liang, L. et al. Complementary Alu sequences mediate enhancer–promoter selectivity. Nature 619, 868–875 (2023).

77. Kamieniarz-Gdula, K. et al. Selective Roles of Vertebrate PCF11 in Premature and Full-Length Transcript Termination. Mol. Cell 74, 158–172.e9 (2019).

78. Wang, R., Nambiar, R., Zheng, D. & Tian, B. PolyA_DB 3 catalogs cleavage and polyadenylation sites identified by deep sequencing in multiple genomes. Nucleic Acids Res. 46, D315–D319 (2018).

79. Steenkamp, E. T., Wright, J. & Baldauf, S. L. The Protistan Origins of Animals and Fungi. Mol. Biol. Evol. 23, 93–106 (2006).

