## Supplemental Tables for "A 5′-end licensing axis enables transcription elongation and splicing across long first introns"

### Supplementary information

#### Supplemental Table 1: Antibodies

| Antibodies | Source | Identifier |
| --- | --- | --- |
| Mouse monoclonal Anti-Flag | Sigma | Cat# F3165; RRID: AB_259529 |
| Rabbit monoclonal Anti-HA | Cell Signaling Technology | Cat# 3724S; RRID: AB_1549585 |
| Rabbit polyclonal Anti-ZC3H18 | Proteintech | Cat# 25807-1-AP; RRID: AB_2721255 |
| Mouse polyclonal Anti-ARS2 | Fan et al.[1] | N/A |
| Rabbit polyclonal Anti-CBP80 | Chi et al.[2] | N/A |
| Rabbit polyclonal Anti-ZCCHC8 | Proteintech | Cat# 23374-1-AP; RRID: AB_2879269 |
| Mouse monoclonal Anti-SNRPA (BJ-7) | SANTA CRUZ | Cat# sc-101149; RRID: AB_2193721 |
| Mouse monoclonal Anti-U1 snRNP 70 (E-4) | SANTA CRUZ | Cat# sc-390988; RRID: AB_3083771 |
| Rabbit polyclonal Anti-SF3B1 | Wang et al.[3] | N/A |
| Rabbit polyclonal Anti-SNRNP40 | Thermo Fisher | Cat# PA5-55331; RRID: AB_2647690 |
| Mouse monoclonal Anti-SRSF3 (7B4 (7B4A12)) | Thermo Fisher | Cat# 33-4200; RRID: AB_2533119 |
| Rabbit polyclonal Anti-RBM26 | Proteintech | Cat# 16823-1-AP; RRID: AB_2175942 |
| Mouse monoclonal Anti-GAPDH | Proteintech | Cat# 60004-1-Ig; RRID: AB_2107436 |

### Supplemental Table 2: Chemicals and kits

| Chemicals and kits | Source | Identifier |
| --- | --- | --- |
| DMEM | Gibco | Cat# 12100061 |
| FBS | Sino Biological | Cat# FBS01 |
| SYBR qPCR SuperMix | Novoprotein | Cat# E096-01A |
| RNase A | Thermo Fisher | Cat# EN0531 |
| TURBO DNase | Invitrogen | Cat# AM2238 |
| Ambion RNase I | Invitrogen | Cat# AM2294 |
| FastAP alkaline phosphatase | Thermo Fisher | Cat# EF0651 |
| RiboLock RNase inhibitor | Thermo Fisher | Cat# EO0382 |
| T4 PNK | NEB | Cat# M0201L |
| T4 RNA Ligase | NEB | Cat# M0204L |
| Proteinase K | Roche | Cat# 3115828001 |
| Q5 PCR Master Mix | NEB | Cat# M0492L |
| Protease inhibitor cocktail | Roche | Cat# 04693132002 |
| ExoSAP-IT | Thermo Fisher | Cat# 78201 |
| Dynabeads MyOne Silane | Thermo Fisher | Cat# 37002D |
| RLT Buffer | Qiagen | Cat# 79216 |
| Dynabeads Protein G | Thermo Fisher | Cat# 10004D |
| Dynabeads Protein A | Thermo Fisher | Cat# 10002D |
| Dynabeads MyOne Streptavidin C1 | Invitrogen | Cat# 65002 |
| SuperScript III Reverse Transcriptase | Invitrogen | Cat# 18080044 |
| AMPure XP beads | Beckman Coulter | Cat# A63880 |
| TRIzol Reagent | Invitrogen | Cat# 15596018 |
| TRIzol LS Reagent | Invitrogen | Cat# 10296028CN |
| Lipofectamine RNAiMAX | Thermo Fisher | Cat# 13778150 |
| Lipofectamine 2000 | Thermo Fisher | Cat# 11668019 |
| VAHTS mRNA Capture Beads | Vazyme | Cat# N401 |
| VAHTS DNA Clean Beads | Vazyme | Cat# N411 |
| VAHTS RNA Clean Beads | Vazyme | Cat# N412 |
| RNA Clean & Concentrator-5 kit | Zymo Research | Cat# R1016 |
| Klenow fragment (3′ to 5′ exo-) | NEB | Cat# M0212S |
| DNA polymerase I, Large (Klenow) fragment | NEB | Cat# M0210S |
| Equalbit 1 × dsDNA HS Assay Kit | Vazyme | Cat# EQ121-01 |
| Equalbit RNA HS Assay Kit | Vazyme | Cat# EQ211-01 |
| RNase H | NEB | Cat# M0297S |
| SuperScript II reverse transcriptase | Thermo Fisher | Cat# 18064022 |
| T4 DNA polymerase | NEB | Cat# M0203S |
| Quick ligase | NEB | Cat# M2200S |
| USER enzyme | NEB | Cat# M5505L |
| DNA Polymerase I (E. coli) | NEB | Cat# M0209L |
| Micrococcal Nuclease | Thermo Fisher | Cat# EN0181 |

| | | |
|---|---|---|
| Biotinylated cytidine (Bis) phosphate | Thermo Fisher | Cat# 20160 |
| RQ1 RNase-Free DNase | Promega | Cat# M6101 |
| 4-thiouridine | Selleck | Cat# E1292 |
| Puromycin | Invitrogen | Cat# A1113803 |
| dTAG-13 | Tocris Bioscience | Cat# 6605 |
| MTSEA-biotin-XX | Biotium | Cat# 90066 |
| Biotin-CTP | Biotium | Cat# 40035 |
| Biotin-UTP | Biotium | Cat# 40033 |
| P-30 column | Bio-Rad | Cat# 7326251 |
| Sarkosyl | Sigma | Cat# L9150 |
| SUPERase In | Ambion | Cat# AM2696 |
| RppH | NEB | Cat# M0356S |
| VAHTS Universal V8 RNA-seq Library Prep Kit for Illumina | Vazyme | Cat# NR605 |
| VAHTS RNA Multiplex Oligos Set1 for Illumina | Vazyme | Cat# N323 |
| QuantSeq 3′ mRNA-Seq V2 Library Prep Kit REV | Lexogen | Cat# 225 |
| HiScript II 1st Strand cDNA Synthesis Kit | Vazyme | Cat# R212 |
| ClonExpress Ultra One Step Cloning Kit V3 | Vazyme | Cat# C117 |
| KOD -Plus- Mutagenesis Kit | TOYOBO | Cat# SMK-101 |

#### Supplemental Table 3: Cell Lines

| Cell Lines | Source | Identifier |
| --- | --- | --- |
| HeLa | Chi et al.[2] | N/A |
| HeLa ZC3H18-dTAG cell | This paper | N/A |
| HeLa CBP80-dTAG cell | This paper | N/A |
| HeLa PHAX-dTAG cell | This paper | N/A |

**Supplemental Table 4: Recombinant DNA**

| Recombinant DNA | Source | Identifier |
| --- | --- | --- |
| Plasmid: HA-ZC3H18 FL | This paper | N/A |
| Plasmid: HA-ZC3H18 F1 (1-503aa) | This paper | N/A |
| Plasmid: HA-ZC3H18 F2 (1-774aa) | This paper | N/A |
| Plasmid: HA-ZC3H18 F3 (1-901aa) | This paper | N/A |
| Plasmid: HA-ZC3H18 F4 (481-953aa) | This paper | N/A |
| Plasmid: HA-ZC3H18 F5 (531-747aa deletion) | This paper | N/A |
| Plasmid: HA-GST | This paper | N/A |
| Plasmid: pcDNA 3.1 | This paper | N/A |
| Plasmid: pcDNA 3.1-U1 snRNA WT | This paper | N/A |
| Plasmid: pcDNA 3.1-GTF2E1 U1 snRNA | This paper | N/A |
| Plasmid: pcDNA 3.1-NAPEPLD U1 snRNA | This paper | N/A |
| Plasmid: pcDNA 3.1-JADE3 U1 snRNA | This paper | N/A |
| Plasmid: pcDNA 3.1-CEP72 U1 snRNA | This paper | N/A |
| Plasmid: PX330-sgZC3H18 | This paper | N/A |
| Plasmid: PX330-sgCBP80 | This paper | N/A |
| Plasmid: PX330-sgPHAX | This paper | N/A |
| Plasmid: ZC3H18-KI donor | This paper | N/A |
| Plasmid: CBP80-KI donor | This paper | N/A |
| Plasmid: PHAX-KI donor | This paper | N/A |

**Supplemental Table 5: Software and Algorithms**

| Software and Algorithms | Source | Identifier |
| --- | --- | --- |
| STAR (v2.7.11a) | Dobin et al.[4] | https://github.com/alexdobin/STAR |
| BWA (v0.7.17) | Li et al.[5] | https://github.com/lh3/bwa |
| Bowtie2 (v2.5.4) | Langmead and Salzberg.[6] | https://github.com/BenLangmead/Bowtie2 |
| fastp (v0.23.4) | Chen[7] | https://github.com/OpenGene/fastp |
| Cutadapt (v4.6) | Martin[8] | http://cutadapt.readthedocs.io/en/stable/guide.html |
| FastQC (v0.12.1) | http://www.bioinformatics.babraham.ac.uk/projects/fastqc/ | https://github.com/s-andrews/FastQC |
| IRFinder (v1.3.1) | Middleton et al.[9] | https://github.com/williamritchie/IRFinder |
| CLIPper | Lovci et al.[10] | https://github.com/YeoLab/clipper |
| featureCounts | Liao et al.[11] | http://subread.sourceforge.net/ |
| DESeq2 | Love et al.[12] | https://github.com/thelovelab/DESeq2 |
| ENCODE eCLIP-seq processing pipeline (v2.2) | Van Nostrand et al.[13] | |
| deepTools (v3.5.3) | Ramírez F et al.[14] | https://github.com/deeptools/deepTools |
| Integrated Genomics Viewer (v2.19.7) | Robinson et al.[15] | |
| R | https://www.r-project.org/ | |
| RStudio | https://www.rstudio.com/ | |
| samtools (v1.17) | Li et al.[16] | https://github.com/samtools/samtools |
| bedtools (v2.31.1) | Quinlan and Hall[17] | https://github.com/arq5x/bedtools2 |
| BBTools (v39.62) | https://bbmap.org | https://github.com/bbushnell/BBTools |

| | | |
| --- | --- | --- |
| Picard | Broad Institute | https://github.com/broadinstitute/picard |
| UMI-tools | Smith et al.[18] | |
| UCSCtools | Kent et al.[19] | |
| SpliceAI | Jaganathan et al.[20] | https://github.com/Illumina/SpliceAI |
| rtracklayer | Lawrence et al.[21] | https://bioconductor.org/packages/release/bioc/html/rtracklayer.html |
| GenomicFeatures | Lawrence et al.[22] | https://bioconductor.org/packages/GenomicFeatures/ |
| BLAST | | https://blast.ncbi.nlm.nih.gov |

**Supplemental Table 6: sgRNAs and ASO sequences**

| | |
| --- | --- |
| **sgRNAs used in this study** | |
| CBP80 sgRNA | CGGTTCCGCGGCGCACCGGA |
| ZC3H18 sgRNA | ACCGTGGGTACCGATGGATG |
| PHAX sgRNA | CCGCGGGAAGATGGCGTTGG |
| **Steric-blocking ASOs used in this study** | |
| Cntl | CCUUCCCUGAAGGUUCCUCC |
| GTF2E1 | AACAAGGUUUACCAAGGCGAAUCC |
| SH3D19 | CGCGCCUCUCACCUGCGGCCGAGU |
| **Gapmer ASOs used in this study** | |
| GTF2E1 | AACAAGGTTTACCAAGGCGAATCC |
| SH3D19 | CGCGCCTCTCACCTGCGGCCGAGT |

#### Supplemental Table 7: Primers

| | | |
| --- | --- | --- |
| **RT-qPCR primers used in this study** | | |
| GTF2E1 pre-mRNA P1 | Forward | CAGCTGTAGTGGGAGTGTTC |
| GTF2E1 pre-mRNA P1 | Reverse | GGGGAGGATAGTTAAGAGGG |
| GTF2E1 pre-mRNA P2 | Forward | GGATGTGAACTTGGCCTATGAA |
| GTF2E1 pre-mRNA P2 | Reverse | GTTCTCCAAGGTACAGGTAGTT |
| SH3D19 P1 | Forward | AAGAGCTACGCGAGCGCCGCGAA |
| SH3D19 P1 | Reverse | AGAGCGCGCAGCTCTGGGTC |
| SH3D19 P2 | Forward | TAATGAGCTGGTTCCTGCTGA |
| SH3D19 P2 | Reverse | AGACATCTAAGGGCAATAGCTAAG |
| GTF2E1 mRNA P1 | Forward | AGTTGAAGCGCTGGGGGCAG |
| GTF2E1 mRNA P1 | Reverse | CAAGGCGAATCCTGGAACACTCC |
| GTF2E1 mRNA P2 | Forward | GCATTGCTTCGGGAGACAGAGG |
| GTF2E1 mRNA P2 | Reverse | CTGGGATTTCTGTGGGTTCTGGC |
| NAPEPLD P1 | Forward | GAGCCTGGGGTGGTTTGGAATTC |
| NAPEPLD P1 | Reverse | CGCGAGGTGCGAAAATTCAAATG |
| NAPEPLD P2 | Forward | GCTCTCGTGCTTCACCATCGC |
| NAPEPLD P2 | Reverse | GTGGTTGTGACTGATAAGGACCG |
| CEP72 P1 | Forward | GAAGAGCGGCTTAGGGCCTCAC |
| CEP72 P1 | Reverse | GGAGTTGCGCGAGAGATCCAAAG |
| CEP72 P2 | Forward | CCAACACCAAGAACTTGACCG |
| CEP72 P2 | Reverse | GGAGTTGCGCGAGAGATCCAAAG |
| PDE7B P1 | Forward | ACGGCATTCAAAGGTCACAGAAC |
| PDE7B P1 | Reverse | CCTGCCATCTCTCTGTGACTCT |
| PDE7B P2 | Forward | GTTTGAGAACCCCGATCAGAATG |
| PDE7B P2 | Reverse | CTCCACATGACATCAACATGCT |
| MTAP P1 | Forward | CTTGGTTCCCTTAGTCCCGAGC |
| MTAP P1 | Reverse | GGCTGGGAGGGCTCATCTCA |
| MTAP P2 | Forward | GAGTGTGCCATATTCCAATGGCT |
| MTAP P2 | Reverse | CACCCCAAGCCCACATGATTTAT |
| MRPL45P2 P1 | Forward | ATTGTTCCTGAAGCATTCTTTGG |
| MRPL45P2 P1 | Reverse | GGACTGAGTCACCAGAACTGG |
| MRPL45P2 P2 | Forward | CTCTTCACTCTCAGCTCCCTTC |
| MRPL45P2 P2 | Reverse | CTGGAACTATAGCTGCGGACTGA |
| JADE3 P1 | Forward | CCATGGGACAGTGTTGACTGCC |
| JADE3 P1 | Reverse | CACTGCTGCTGACAGGCCTATG |
| JADE3 P2 | Forward | GTTACCACTCCGACCGGACTCAC |
| JADE3 P2 | Reverse | CAGGCCTATGGCGTTTCATCCTG |
| GAPDH | Forward | AGGGCTGCTTTTAACTCTGGT |
| GAPDH | Reverse | CCCCACTTGATTTTGGAGGGA |
| 18S-rRNA | Forward | GGCCCTGTAATTGGAATGAGTC |
| 18S-rRNA | Reverse | CCAAGATCCAACTACGAGCTT |
| **Cloning primers used in this study** | | |
| donor ZC3H18-N-FKBP-KI left arm | Forward | GAGCCACCGTACCTGGCCAG |

| | | |
|---|---|---|
| donor ZC3H18-N-FKBP-KI left arm | Reverse | CGGTACCCACGGTTCTGCAA |
| donor ZC3H18-N-FKBP-KI right arm | Forward | GATGTGGCCGAGAGCCCTGA |
| donor ZC3H18-N-FKBP-KI right arm | Reverse | GCCTCTGCTCATTCTCGATTTCTGG |
| donor CBP80-N-FKBP-KI left arm | Forward | AAAATGACGGCCAGCCGGCAA |
| donor CBP80-N-FKBP-KI left arm | Reverse | GCTGCCCTCCGGTGCGCC |
| donor CBP80-N-FKBP-KI right arm | Forward | TCGCGGCGGCGGCACAGCGACG |
| donor CBP80-N-FKBP-KI right arm | Reverse | GTTTTCTAGCACTCTCTCTCACACAAGG |
| donor PHAX-N-FKBP-KI left arm | Forward | GAGGTCCGGTCCAGCCAAT |
| donor PHAX-N-FKBP-KI left arm | Reverse | CTTCCCGCGGTGCGCTGCGC |
| donor PHAX-N-FKBP-KI right arm | Forward | GCGTTGGAGGTCGGCGATAT |
| donor PHAX-N-FKBP-KI right arm | Reverse | GAACCCGGGAGGCGGAG |

**Supplemental Table 8: Summary of sequencing experiments and biological replicates included in the manuscript.**

| Sequencing assay | Perturbation | Time point | Biological replicates per condition |
| --- | --- | --- | --- |
| TT-seq | CBP80 dTAG | 12 h | n = 2 |
| TT-seq | ZC3H18 dTAG | 6 h | n = 2 |
| TT-seq | PHAX dTAG | 6 h | n = 2 |
| RNA-seq | CBP80 dTAG | 12 h | n = 2 |
| RNA-seq | ZC3H18 dTAG | 6 h | n = 2 |
| QuantSeq | CBP80 dTAG | 12 h | n = 2 |
| QuantSeq | ZC3H18 dTAG | 6 h | n = 2 |
| ZC3H18 eCLIP-seq | / | / | n = 2 |
| PRO-seq | ZC3H18 dTAG | 6 h | n = 2 |
| CRIC-seq | ZC3H18 dTAG | 6 h | n = 3 |
| poly(A) RNA-seq | ZC3H18 dTAG | 12 h | n = 2 |
| ZC3H18 frag. rescue RNA-seq | ZC3H18 dTAG | 6 h | n = 2 |

### Supplemental reference



1. Fan, J. *et al.* Exosome cofactor hMTR4 competes with export adaptor ALYREF to ensure balanced nuclear RNA pools for degradation and export. *EMBO J.* **36**, 2870–2886 (2017).
2. Chi, B. *et al.* Aly and THO are required for assembly of the human TREX complex and association of TREX components with the spliced mRNA. *Nucleic Acids Res.* **41**, 1294–1306 (2013).
3. Wang, K. *et al.* A U2-snRNP–independent role of SF3b in promoting mRNA export. *Proc. Natl. Acad. Sci.* **116**, 7837–7846 (2019).
4. Dobin, A. *et al.* STAR: ultrafast universal RNA-seq aligner. *Bioinformatics* **29**, 15–21 (2013).
5. Li, H. & Durbin, R. Fast and accurate long-read alignment with Burrows–Wheeler transform. *Bioinformatics* **26**, 589–595 (2010).
6. Langmead, B. & Salzberg, S. L. Fast gapped-read alignment with Bowtie 2. *Nat. Methods* **9**, 357–359 (2012).
7. Chen, S. fastp 1.0: An ultra-fast all-round tool for FASTQ data quality control and preprocessing. *iMeta* **4**, e70078 (2025).
8. Martin, M. Cutadapt removes adapter sequences from high-throughput sequencing reads. *EMBnet.journal* **17**, 10–12 (2011).
9. Middleton, R. *et al.* IRFinder: assessing the impact of intron retention on mammalian gene expression. *Genome Biol.* **18**, 51 (2017).
10. Lovci, M. T. *et al.* Rbfox proteins regulate alternative mRNA splicing through evolutionarily conserved RNA bridges. *Nat. Struct. Mol. Biol.* **20**, 1434–1442 (2013).
11. Liao, Y., Smyth, G. K. & Shi, W. featureCounts: an efficient general purpose program for assigning sequence reads to genomic features. *Bioinformatics* **30**, 923–930 (2014).
12. Love, M. I., Huber, W. & Anders, S. Moderated estimation of fold change and dispersion for RNA-seq data with DESeq2. *Genome Biol.* **15**, 550 (2014).
13. Van Nostrand, E. L. *et al.* Robust transcriptome-wide discovery of RNA-binding protein binding sites with enhanced CLIP (eCLIP). *Nat. Methods* **13**, 508–514 (2016).

14. Ramírez, F. *et al.* deepTools2: a next generation web server for deep-sequencing data analysis. *Nucleic Acids Res.* **44**, W160–W165 (2016).

15. Robinson, J. T. *et al.* Integrative genomics viewer. *Nat. Biotechnol.* **29**, 24–26 (2011).

16. Li, H. *et al.* The Sequence Alignment/Map format and SAMtools. *Bioinformatics* **25**, 2078–2079 (2009).

17. Quinlan, A. R. & Hall, I. M. BEDTools: a flexible suite of utilities for comparing genomic features. *Bioinformatics* **26**, 841–842 (2010).

18. Smith, T., Heger, A. & Sudbery, I. UMI-tools: modeling sequencing errors in Unique Molecular Identifiers to improve quantification accuracy. *Genome Res.* **27**, 491–499 (2017).

19. Kent, W. J., Zweig, A. S., Barber, G., Hinrichs, A. S. & Karolchik, D. BigWig and BigBed: enabling browsing of large distributed datasets. *Bioinformatics* **26**, 2204–2207 (2010).

20. Jaganathan, K. *et al.* Predicting Splicing from Primary Sequence with Deep Learning. *Cell* **176**, 535-548.e24 (2019).

21. Lawrence, M., Gentleman, R. & Carey, V. rtracklayer: an R package for interfacing with genome browsers. *Bioinformatics* **25**, 1841–1842 (2009).

22. Lawrence, M. *et al.* Software for Computing and Annotating Genomic Ranges. *PLoS Comput. Biol.* **9**, e1003118 (2013).
